# Age, renewal, and visibility in metastatic spread

**DOI:** 10.64898/2026.11.27.769696

**Authors:** Panagiotis Gavriliadis, Georgios Lolas, Themis Matsoukas

**Affiliations:** INCELLia, 96 Dimitriou Gounari Street, Marousi, Athens, Greece; School of Naval Architecture and Marine Engineering, National Technical University of Athens, 15780, Athens, Greece; Research Unit of Advanced, Composite Nano-Materials and Nanotechnology, School of Chemical Engineering, National Technical University of Athens, 15780, Athens, Greece; 3rd Department of Internal Medicine and Laboratory, Oncology Unit, National and Kapodistrian University of Athens, 11527, Athens, Greece; SAMRC Precision Oncology Research Unit (PORU), Pan African Cancer Research Institute (PACRI), University of Pretoria, Hatfield, South Africa; State College, PA, USA

**Keywords:** metastasis, age-structured model, renewal equation, Euler–Lotka equation, Gompertz growth, moment dynamics

## Abstract

The mathematical model of Iwata, Kawasaki and Shigesada (IKS; Iwata et al. 2000) describes the dynamic evolution of the distribution of tumors produced through continuous metastasis and growth of tumors emitted from a primary tumor. We recast the IKS model in terms of the age of the tumor, the time since the metastasis first appeared as a single cell. In this transformed space, transport advances with unit speed and the McKendrick–von Foerster equation reduces to a simple advection partial differential equation, which permits full mathematical analysis. For general growth and seeding laws we derive the long-time growth rate from an Euler–Lotka equation, together with the stable age distribution and the reproduction number of a metastasis. A closed hierarchy of moments gives the number, mean age and total size of the metastases from one scalar equation. For Gompertz growth the Euler–Lotka equation is explicit and yields the seeding coefficient from the growth rate. For a fixed detection size we obtain an exact delay identity: the metastases detectable at any time are those that existed earlier by the time needed to reach that size. Numerical solutions show that the long-time formulas become accurate only after several years.

## 1 Introduction

Cancer kills mainly through its metastases. Most cancer patients die of secondary tumors that have grown in distant organs, while removing or controlling the primary tumor does not stop cancer cells that have already spread (Dillekås et al. 2019; Massagué and Obenauf 2016). These cells can leave the primary tumor early, and a metastasis, or metastatic lesion, has to grow for months or years before it can be seen (Klein 2009, 2020). Conventional imaging detects a metastasis only when it contains roughly 10^7^–10^9^ cells, that is, when it is a few millimeters to about a centimeter across (Friberg and Mattson 1997; Del Monte 2009). A patient may therefore carry metastases that present imaging cannot show, at diagnosis and after treatment of the primary tumor, and by the time one of them is detected it may already have seeded others. A scan shows the disease as it was some time ago, as the light of a distant star shows the star as it was when the light left it. It is these undetected metastases that later appear as relapse (Klein 2020), and they are the part of the disease about which least is known. Liquid biopsies try to reach them: tumor DNA circulating in the blood can signal residual disease or a coming relapse before anything shows on a scan, at least in some patients (Abbosh et al. 2023; Nakamura et al. 2024; Tie et al. 2025). But a blood test does not say how many metastases there are, how large they are or when they started. A quantitative description of the undetected metastases therefore has to come from a model of how metastases are founded and grow.

Mathematical oncology offers several kinds of such models (Anderson and Maini 2018; Chaplain and Preziosi 2025), and a recent review sorts the models of metastasis into a few mathematical approaches (Zakrajsek et al. 2026). Stochastic models treat the founding of each metastasis as a chance event and describe what an individual patient may carry (Hanin et al. 2006; Michor et al. 2006; Haeno et al. 2012; Hanin et al. 2016; Hanin and Rose 2018; Szczurek et al. 2020). Agent-based models follow single cells and their surroundings, and machine-learning models predict relapse from clinical data without describing how it comes about. Deterministic models follow the average behavior of the whole population of metastases. One of the most widely used deterministic models is the Iwata, Kawasaki and Shigesada (IKS; Iwata et al. 2000).

The IKS model treats the metastases of a patient as a population structured by size: its unknown is the number of metastases of each size at each time. The primary tumor grows according to a given growth law, the Gompertz law in the original paper, and seeds new metastases at a rate that increases with its size. Each metastasis starts from a single cell, grows by the same law as the primary tumor and seeds metastases of its own at the same size-dependent rate. Growth moves the metastases towards larger sizes, and the seeding by the primary tumor and by all existing metastases adds new ones at the smallest size. With four parameters, two for growth and two for seeding, the model gives the number of metastases above any size at any time, including those too small to be detected. Iwata et al. (2000) estimated these parameters from the metastases of one patient with hepatocellular carcinoma. The model has since been studied from several sides. Its mathematical and numerical analysis is due to Struckmeier (2003), Barbolosi et al. (2009) and Devys et al. (2009), and it has been extended to include angiogenesis (Benzekry 2011) and the action of anticancer agents (Benzekry et al. 2012). Hartung (2015) reformulated it as integral equations, which can be solved efficiently. It has been tested against data from mice (Hartung et al. 2014; Baratchart et al. 2015; Benzekry et al. 2016, 2024) and applied to patients, for brain metastases in lung cancer (Bilous et al. 2019) and for relapse after early breast cancer (Nicolò et al. 2020; Bigarré et al. 2023). In all of this work the state of a metastasis is expressed by its size. Size is what imaging measures, but it is not the only variable that can be used. As long as all metastases follow the same growth law and none shrinks, the size of a metastasis is fixed by its age, the time since a single cell founded the metastatic tumor. In an earlier paper we introduced age as a state variable, formulated a recursive solution in which each generation of metastases is calculated from the previous generation, and discussed the numerical advantages associated with the solution of the transformed equation (Gavriliadis et al. 2026). There is a further advantage in working with the age of the tumor. Growth in size slows down as a metastasis gets larger, whereas every metastasis ages at the same speed, and in terms of age the whole model comes down to one equation for the rate at which new metastases are founded. Equations of this kind, called renewal equations, have been used for about a century to study human populations and epidemics (McKendrick 1925; von Foerster 1959; Webb 1985; Inaba 2017).

In the present paper we treat all generations together and present a complete mathematical analysis of the governing equation and a systematic calculation of all quantities of interest. We obtain the rate *λ*_0_ at which the number of metastases grows in the long run, their age and size distributions, and the reproduction number *R*_0_, the number of new metastases that one metastasis founds over its lifetime. We show that the number of metastases satisfies an equation of its own, from which their mean age and total size follow. For metastases that become detectable at a fixed size, reached at the visibility age *τ*_vis_, those seen at time *t* are exactly those that existed at time *t − τ*_vis_. These results hold for general growth and seeding laws; for the Gompertz growth and power-law seeding of the IKS model the equation for *λ*_0_ is explicit and gives the seeding coefficient once *λ*_0_ is known. Finally, we solve the model numerically and determine the time from which the long-time formulas hold. The results do not yet give a way to count the metastases of an individual patient, but they show what must be measured to test the model.

In Section 2 we rewrite the model in terms of age. In Section 3 we derive the long-time growth rate, the age distribution and the reproduction number. In Section 4 we give the number, mean age and total size of the metastases, and the relations between the detectable metastases and the rest of the population. We test the long-time formulas with a numerical example in Section 5, and discuss in Section 6 the limits of the model and its possible extensions. Derivations and numerical methods are detailed in Online Resource 1.

## 2 An age-structured metastatic model

In this section we rewrite the IKS model with the age of a lesion in place of its size (Section 2.1) and show that the age-based model is solved by one function of time, the rate at which new lesions are founded (Section 2.2).

### 2.1 Formulation

#### Size-structured model

In the IKS model (Iwata et al. 2000), the primary tumor of size *x*_*p*_ grows at a size-dependent rate *g*(*x*_*p*_), the number of cells it gains per unit time, and produces new colonies of unit size (*x* = 1) at rate *β*(*x*_*p*_). The essential idea is self-similarity: every metastatic colony behaves like a new primary, delayed in time. A lesion currently at size *x* increases in size under the very same growth law *g*(*x*), and it disseminates further colonies through the same emission function *β*(*x*). In effect, growth and spread are governed everywhere in the system by one pair of functions, *g* and *β*, respectively.

Let [1, *x*_max_) be the size domain, where *x*_max_ ∈ (1, +*∞* ]. Throughout the baseline model, we assume that *g* is positive and continuously differentiable on this domain, that *β* is nonnegative and locally integrable, and that no metastases are present at *t* = 0. A newly formed metastatic lesion is assigned the initial size *x*_0_ = 1, corresponding to one cell. The primary tumor size *x*_*p*_(*t*) satisfies *dx*_*p*_*/dt* = *g*(*x*_*p*_), with prescribed *x*_*p*_(0) ∈ [1, *x*_max_).

Let *ρ*(*x*; *t*) denote the distribution of metastatic lesions of size *x* at time *t*, so that *ρ*(*x*; *t*) *dx* counts the colonies between *x* and *x* + *dx* in the continuous population description. The time evolution of *ρ* follows a McKendrick–von Foerster transport equation (McKendrick 1925; von Foerster 1959)

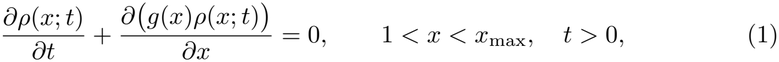

with a birth boundary at *x* = 1 that aggregates seeding from the primary tumor together with seeding from all existing metastases:

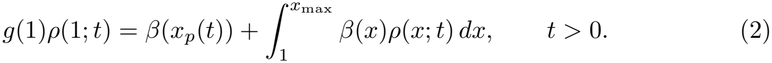

The initial condition is *ρ*(*x*; 0) = 0 for 1 ≤ *x* < *x*_max_.

#### Age-structured reformulation

Previously we transformed the *tumor size* variable *x* into the *tumor age τ*, defined as the elapsed time required for a lesion that starts at unit size *x* = 1 to reach size *x* = *x*(*τ* ) (Gavriliadis et al. 2026). In these terms, size and age are related by the growth equation

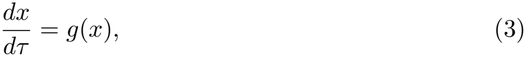

with *x*(0) = 1 and *τ* (1) = 0. Equivalently,

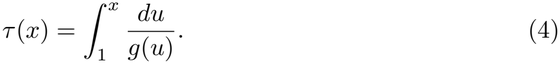

As long as the growth rate *g*(*x*) remains positive, the map between size and age is strictly monotone. We further assume that 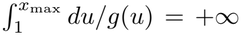, so that the size domain corresponds to all ages *τ ≥*0 and the growth trajectory exists for every finite age. Either variable can therefore be expressed in terms of the other,

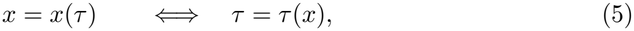

so the state of a tumor can be described equivalently in terms of its size or its age.

The size distribution of metastatic lesions, *ρ*(*x*; *t*), has a natural counterpart in age space, the age distribution *ϕ*(*τ* ; *t*), where *ϕ*(*τ* ; *t*) *dτ* counts lesions with age between *τ* and *τ* + *dτ* at time *t*. The two descriptions are connected by the change of variables

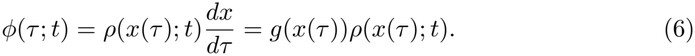

With *dx/dτ* given by (3), applying (6) to (1) and (2) yields the age-structured formulation

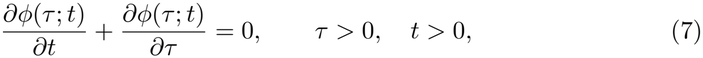

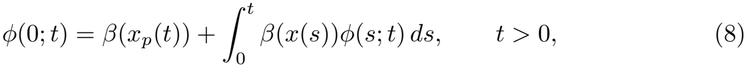

together with the initial condition *ϕ*(*τ* ; 0) = 0 for *τ≥* 0. The upper limit in (8) is *t* because no lesion can be older than *t* when the initial metastatic population is empty. Further details are given in Supplementary Note S1.

In age space, transport occurs at unit speed, so the McKendrick–von Foerster equation becomes a simple advection partial differential equation. New metastatic colonies enter at age *τ* = 0 through the boundary condition, which accounts for seeding from the primary tumor and all existing metastases.

#### Gompertz growth and metastatic emission

For concreteness, we follow Iwata et al. (2000) and adopt the Gompertz growth law both for the primary and metastatic tumor growth,

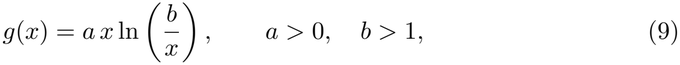

where *b* is the limiting lesion size. Similarly, we adopt the power-law rate of Iwata et al. (2000) for the emission of metastases

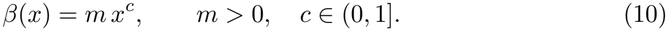

For this growth law, *x*_max_ = *b*: *g* is positive on [1, *b*) and 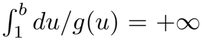. Consequently, a lesion founded at unit size approaches *b* as its age tends to infinity and does not reach *b* at any finite age.

More generally, integrating (9) from a reference size *x*_0_ ∈ (0, *b*) gives

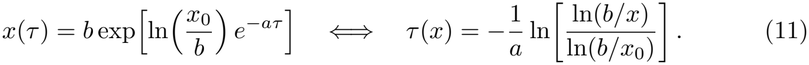

Here age is measured from *x*_0_, and the corresponding size domain is [*x*_0_, *b*). The unit-size convention used above sets *x*_0_ = 1, giving 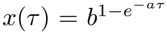 . The same approach can be used with other choices of the growth law *g*(*x*) and emission law *β*(*x*) satisfying the stated assumptions. A complete list of symbols and notation is provided in Supplementary Note S8: Notation.

### 2.2 Solving the age-structured model

#### Characteristic solution

Each metastatic tumor of age *τ* represents the time elapsed since it was born at unit size. If we know when a cohort of tumors is born (age = 0), then at a later time *t* the members of that cohort have age *τ* = *t* − (birth time). In the age–time plane, this means solutions move along straight lines of slope one. Using the *method of characteristics* (see, e.g., Iannelli 1995; Martcheva 2015; Inaba 2017), we have

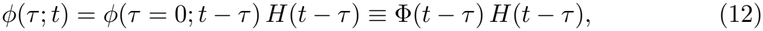

where *H*(*u*) is the Heaviside step function and Φ is defined

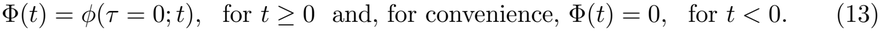

To explicitly identify the solution, we need to calculate the function Φ(*t*).

#### Renewal equation for the birth flux

Substituting (12) into the boundary condition (8) and using (13) yields the linear Volterra convolution equation of the second kind

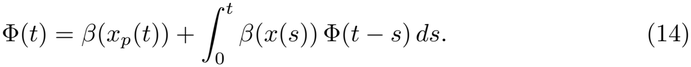

also known as the *renewal* or the *Lotka equation* (see, e.g., Inaba 2017).

For locally integrable *β*(*x*_*p*_(*·*)) and *β*(*x*(*·*)), the renewal equation has a unique locally integrable solution Φ on every finite interval; Φ is continuous if *β*(*x*_*p*_(*·*)) is continuous, and nonnegative because *β ≥* 0 (Gripenberg et al. 1990).

At *t* = 0 the renewal equation gives Φ(0) = *β*(*x*_*p*_(0)) = *m*. Since *ϕ*(*τ* ; 0) = 0, the age density jumps by *m* at *τ* = *t*, the age of the oldest lesions; this corresponds to the discontinuity along *x* = *x*_*p*_(*t*) in the size-structured IKS model (Struckmeier 2003; Barbolosi et al. 2009; Hartung 2015) and does not affect any integral quantity. The age density then follows from (12).

#### Renewal representation of the age distribution

Replacing *t* by *t− τ* in (14) and using (12) gives

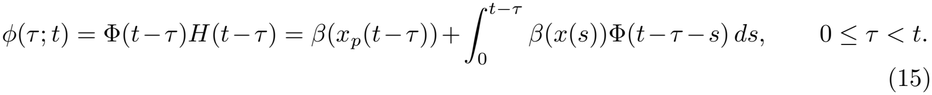

Using *ϕ*(*s*; *t − τ* ) = Φ(*t − τ − s*) for 0 *≤ s ≤ t − τ*, this can equivalently be written as

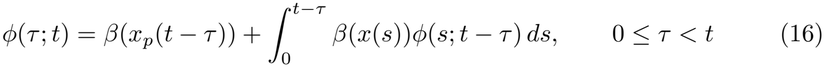

Here *H*(*t −τ* ) = 0 for *τ > t*, so *ϕ*(*τ* ; *t*) = 0 for *τ > t*.

The first term on the right-hand side of (16) represents the contribution from the primary tumor at time *t −τ* . Metastases formed at that time have age *τ* at time *t*. In the integral term, *ϕ*(*s, t− τ* ) *ds* represents the number of metastatic lesions with ages between *s* and *s* + *ds* at time *t− τ*, while *β*(*x*(*s*)) describes their production of new metastases. Integration over *s* gives the contribution from all metastatic lesions present at that time. Equation (16) is the same renewal representation used in our earlier formulation (Gavriliadis et al. 2026). Here, we obtain it directly from the age-structured model using the method of characteristics.

## 3 Long-time behavior of the age distribution

This section derives the long-time behavior of the model from the renewal equation: its solution by Laplace transform (Section 3.1), the growth rate *λ*_0_, the amplitude *A* and the stable age distribution (Section 3.2), the reproduction number *R*_0_ (Section 3.3), and the explicit form of these results for the growth and seeding laws of the IKS model (Section 3.4).

### 3.1 Laplace transform of the renewal equation

Applying the Laplace transform with respect to time to the Volterra equation (14) and using the convolution property, we obtain the relation

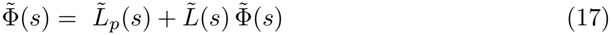

where *L*(*t*) ≡ *β*(*x*(*t*)), *L*_*p*_ (*t*) ≡*β*(*x*_*p*_ (*t*)) and the functions with the tildes denote the corresponding Laplace transforms, e.g., 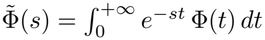. Solving equation (17) for 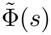 yields:

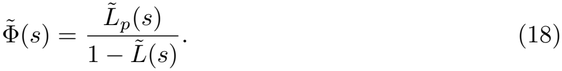

Since *ϕ*(*τ* ; *t*) = Φ(*t − τ* ) *H*(*t − τ* ), its Laplace transform in time is

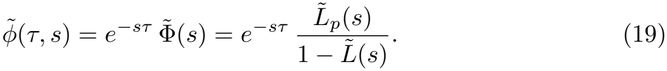

If 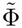 admits an explicit inverse transform, then Φ(*t*) is recovered in closed form for *t >* 0, and *ϕ* follows from (12).

### 3.2 Asymptotics, Euler–Lotka condition

#### Malthusian parameter and asymptotic growth

The long-time behavior of Φ(*t*) can be determined using renewal theory. We assume that *L, L*_*p*_ *≥* 0 are continuous, that there exists a *λ*_0_ > 0 satisfying the Euler–Lotka equation (Sharpe and Lotka 1911)

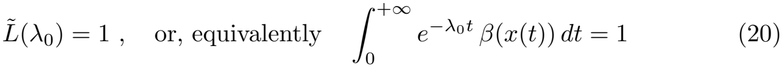

and that the conditions of the key renewal theorem are satisfied (Feller 1971). If a positive solution *λ*_0_ exists, it is unique because

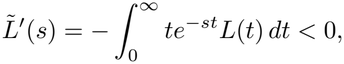

so that 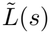 is strictly decreasing. Under these assumptions, renewal theory gives the long-time behavior (Feller 1971; Cushing 1998; Inaba 2017)

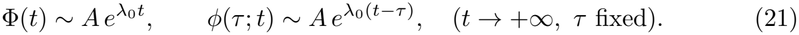

The constant *A* is given by

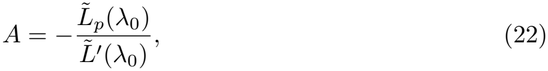

where

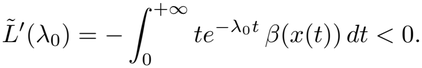

Since 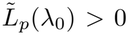 and 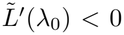, *A >* 0; *A* is the residue of 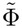 at the simple pole *s* = *λ*_0_. Thus *λ*_0_ sets the long-term growth rate of the metastatic population and *A* its magnitude. Supplementary Note S2 derives (21) from the long-time behavior of *ρ*(*x*; *t*) in the IKS model.

#### Remark

The amplitude *A* has a direct meaning. Since 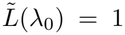, the function 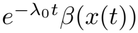 is a probability density in *t*, and 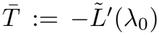 is its mean: the age at which a lesion founds its daughters, averaged with the weight 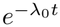 imposed by population growth. This is the mean generation time of renewal theory (see, e.g., Feller 1971; Inaba 2017). When the primary tumor starts at unit size and follows the same law as the metastases, *L*_*p*_ = *L* and (22) reduces to 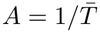.

#### Stable age distribution

For large times, the age density, normalized by the total number of lesions, approaches an exponential distribution with mean 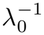:

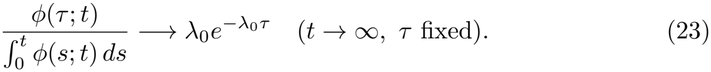

This result is the zero-mortality analogue of the McKendrick–von Foerster age profile derived by Martcheva (2015) and of the stable age distribution described by Inaba (2017).

### 3.3 Reproduction number and the Malthusian parameter

#### Reproduction number

We introduce the reproduction number of a single metastatic lesion as

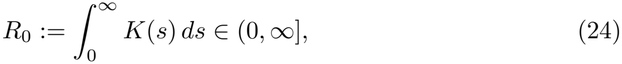

where the reproduction kernel *K*(*τ* ) := *β*(*x*(*τ* )) *l*(*τ* ) combines metastatic emission with lesion survival. Here, *l*(*τ* ) is the probability that a lesion is still present and able to produce new metastases at age *τ* . Thus, *R*_0_ is the expected number of new lesions produced by one lesion during its lifetime (see, e.g., Feller 1971; Cushing 1998; Inaba 2017). In the present age-structured model there is no loss term, so *l*(*τ* ) ≡ 1 and *K*(*τ* ) = *β*(*x*(*τ* )). Therefore,

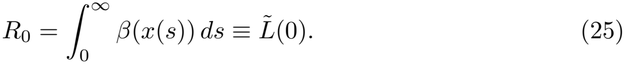

#### Relation to the Euler–Lotka condition

Standard renewal theory (see, e.g., Feller 1971; Cushing 1998; Inaba 2017) relates *R*_0_ to the existence of a positive solution of the Euler–Lotka equation for the metastatic renewal process:

- If *R*_0_ < 1, there is no positive solution of the Euler–Lotka equation.
- If *R*_0_ = 1, the corresponding solution is *λ*_0_ = 0.
- If *R*_0_ *>* 1, the Euler–Lotka equation has a unique positive solution *λ*_0_ *>* 0.

These statements describe the renewal process generated by metastatic lesions themselves. However, the primary tumor can also continue to produce new metastases. Therefore, when *R*_0_ *≤* 1, the long-time behavior of the total metastatic population cannot be determined from *R*_0_ alone and may also depend on the contribution of the primary tumor.

Within the model, a therapy that brings *R*_0_ below one, by eliminating small lesions, preventing their establishment or blocking their seeding, would change the long-term course of the disease even without shrinking any visible lesion. In the baseline model no lesion is ever lost and *R*_0_ is infinite (Section 3.4).

### 3.4 Gompertz growth: Laplace representation and parameter dependence

#### Gompertz renewal kernel

We now consider the case of Gompertz growth and power–law metastatic emission, with the initial lesion size *x*_0_ = 1,

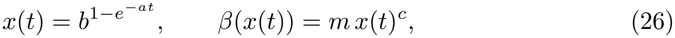

with *a >* 0, *b >* 1, *m >* 0 and *c* ∈ (0, 1]. In this case the time-dependent emission rate

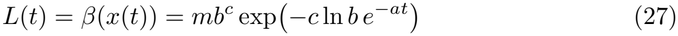

remains strictly positive and converges to a positive constant,

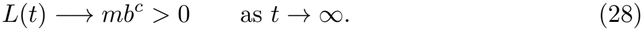

Hence

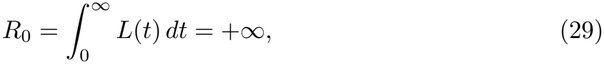

so the renewal kernel *L* is not integrable and a positive *λ*_0_ exists for every *m >* 0, a consequence of assuming no lesion loss (see Section 3.3).

#### Euler–Lotka parameter relation

The Laplace transform of *L*(*t*) admits the following representation (see Supplementary Note S2.3)

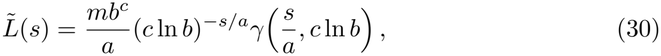

where 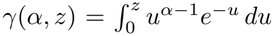 denotes the lower incomplete gamma function. The Euler–Lotka characteristic equation (20) determines the Malthusian exponent *λ*_0_ as the positive solution of

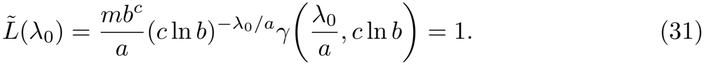

Equation (31) is equivalent to the characteristic equation derived by Iwata et al. (2000) for the size-structured model (Supplementary Note S2.2). An equivalent Kummer-function form of 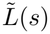 is given in Supplementary Note S7.

In Eq. (31) the emission coefficient *m* appears only as a factor, so the equation can be solved explicitly for it: for given *a, b, c* and *λ*_0_,

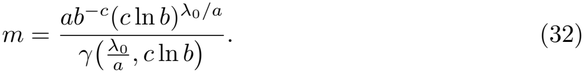

This gives *m* when *λ*_0_ is estimated from data, for example from moment ratios or, with an appropriate observation model, from longitudinal clinical data. The Euler–Lotka condition is a single equation in (*a, b, m, c*): *λ*_0_ determines one of these parameters when the other three are known, but not all four.

## 4 Age moments and renewal description of metastases

This section derives the moments of the age distribution, which give the number of lesions, their mean age and their total size. Sections 4.1 and 4.2 treat all lesions, and Sections 4.3 and 4.4 the lesions above a detection threshold.

### 4.1 Age moments and asymptotic identities for λ_0_ and A

#### Age moments

For *k* = 0, 1, 2, … we define the *age moments*

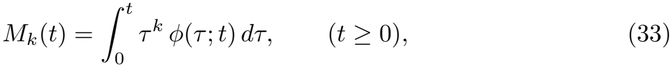

where the upper limit is *t* because *ϕ*(*τ* ; *t*) = 0 for *τ > t*. The zeroth moment *M*_0_(*t*) is the *total number of metastatic lesions* (*metastatic count* ) at time *t*, and the first moment *M*_1_(*t*) is the *total age of the metastatic population* at time *t*, so that *M*_1_(*t*)*/M*_0_(*t*) is their *mean age* at time *t*.

#### Moment asymptotics

Using the renewal asymptotics 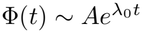 from (21), we obtain (see Supplementary Note S5, Proposition 1) that, for every fixed *k ≥* 0,

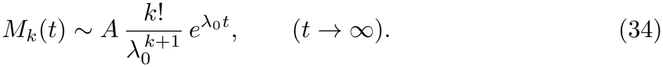

In particular,

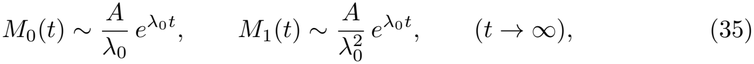

so the mean age converges to the inverse Malthusian exponent,

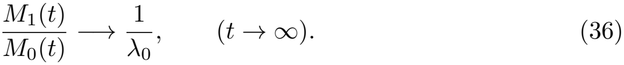

#### Asymptotic identities for λ_0_ and A

A direct corollary of (34) is that the ratios of successive moments stabilize:

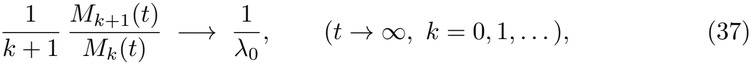

so these ratios give 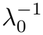 once the asymptotic regime has been reached. In computations, the asymptotic regime can be taken as reached when the ratios (37) for *k* = 0, …, 3 agree within a chosen tolerance.

Once *λ*_0_ is known, (34) also gives the amplitude *A*: for each fixed *k ≥* 0,

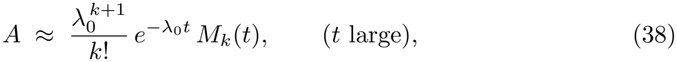

with the cases *k* = 0 and *k* = 1 corresponding to

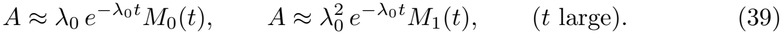

### 4.2 Moment hierarchy and a renewal equation for the metastatic count

#### Moment hierarchy

The age–structured equation together with the boundary condition *ϕ*(0; *t*) = Φ(*t*) leads to a system of ordinary differential equations for the moments of the age distribution *M*_*k*_(*t*), *k* = 0, 1, 2, …. As shown in Supplementary Note S5 (Proposition 2), these moments satisfy

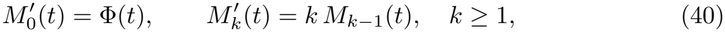

with *M*_*k*_(0) = 0. Once *M*_0_(*t*) is known, all higher age moments follow by successive integration of (40). Walker and Byrne (2025) showed for discretely structured growth models that such exact reductions to a few moment equations exist only under restrictive conditions. Here the reduction is possible because every lesion ages at the same speed and none is lost.

#### Renewal equation for the metastatic count

Using 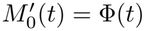 in the renewal equation for Φ(*t*) and integrating in time gives an equation directly for the total number of metastatic lesions:

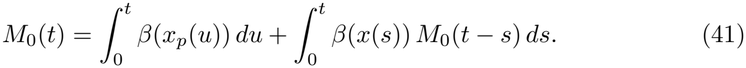

The first term represents metastases produced by the primary tumor, while the second represents metastases produced by existing metastatic lesions. Equation (41) coincides with the integral equation for the number of metastases derived by Hartung (2015) directly from the size-structured model; here it follows from the moment hierarchy (40).

#### Connection with size moments

The metastatic count *M*_0_(*t*) also links the age-structured formulation to moments of the size distribution *ρ*(*x*; *t*). As shown in Supplementary Note S6, for each *k ≥* 0, the *k*th size moment 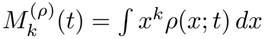 can be expressed in terms of *M*_0_(*t*) and the age–size relation *x*(*τ* ).

In particular, 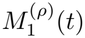 is the total size of the metastatic population. It satisfies a renewal equation equivalent to the total-metastatic-size formulation of Hartung (2015) and can be expressed entirely in terms of *M*_0_(*t*); see Supplementary Note S6, Eqs. (S62) and (S65)–(S66).

### 4.3 Visible metastatic count and detection delay

#### Visibility threshold and visibility age

We represent detectability by a fixed size threshold *x*_vis_, with *x*_0_ ≤ *x*_vis_ < *b*, as is standard in IKS-type models (Benzekry et al. 2012).

In the model, an individual metastatic lesion becomes detectable once its size reaches *x*_vis_. Since lesion size and age are related through the growth law *x*(*τ* ), this size threshold corresponds to a *visibility age*

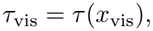

which is the time required for a metastatic lesion to grow from its initial size *x*_0_ = 1 to the detection threshold *x*_vis_. The same threshold is applied to every metastatic lesion and does not depend on the primary tumor. For the Gompertz growth law 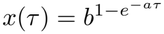, the visibility age is

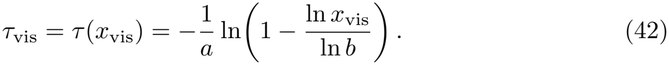

#### Visible count and delay relation

The *number of visible metastases* at time *t* is

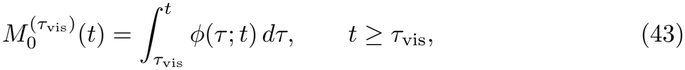

which counts the lesions that have reached the visibility age *τ*_vis_ and therefore the size threshold *x*_vis_.

Using *ϕ*(*τ* ; *t*) = Φ(*t − τ* ) and changing variables in the truncated integral gives

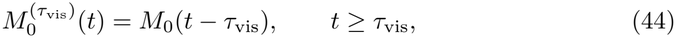

while 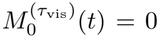 for *t* < *τ*_vis_. Thus, the number of visible metastases at time *t* is exactly the total number of metastases at the earlier time *t* − *τ*_vis_: the detection threshold delays the count by the visibility age *τ*_vis_.

The relation has a direct consequence for the design of trials. An intervention that acts only on the founding of new lesions, leaving their growth unchanged, cannot alter the visible count during the first *τ*_vis_ after it starts, however large its effect on the invisible lesions. Its effect on imaging is necessarily delayed, and a trial read out earlier than *τ*_vis_ would miss it.

#### Long-time visible fraction

Combining (44) with the asymptotic behavior of *M*_0_(*t*) in (34) gives

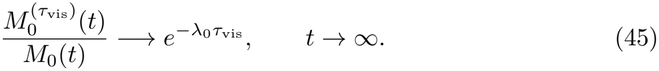

Thus, 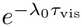 is the long-time fraction of metastatic lesions that have reached the detection threshold. This result follows under the assumptions of a common deterministic growth law and a fixed detection threshold. A detailed derivation and the renewal (Volterra) equation for the visible metastatic count 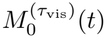 are given in Supplementary Note S5 (Proposition 5).

### 4.4 Visible age moments: reconstruction and asymptotics

For any fixed visibility age *τ*_vis_ *>* 0 and *k* = 0, 1, 2, …, we define the *truncated moments*

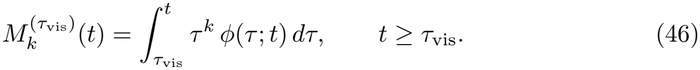

Here 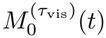 is the *number of visible metastases* at time *t*, and 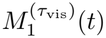 is the *total age of the visible metastatic population* at time *t*.

#### Reconstruction of the first two age moments

The first visible age moment satisfies an exact finite-time relation with the full moments. Using the characteristic solution (12) and changing variables in (46) gives

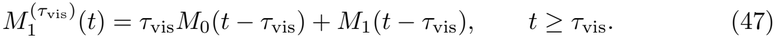

Combining (47) with (44) gives

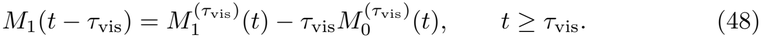

Setting *t* = *τ*_vis_ + *s* in (44) and (48) therefore gives

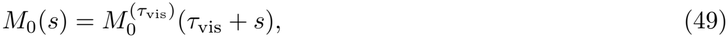

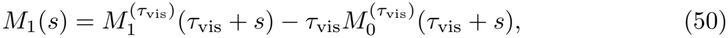

for *s ≥* 0. Hence, knowledge of the first two visible age moments for *t ≥ τ*_vis_ determines exactly the corresponding full-population moments *M*_0_(*s*) and *M*_1_(*s*) for all *s ≥* 0.

#### Mean-age shift relation

The reconstruction relations (49) and (50) immediately give

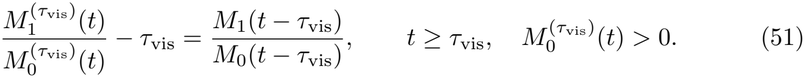

Thus, after subtracting the visibility age, the mean age of the visible metastatic population at calendar time *t* is exactly the mean age of the full metastatic population at the earlier time *t − τ*_vis_.

Equivalently, with *t* = *τ*_vis_ + *s*,

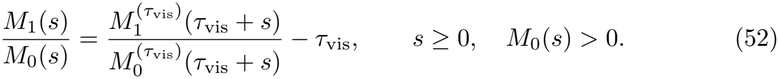

#### Asymptotic behavior of visible moments

Using the asymptotic form 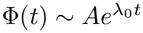 from (21), Supplementary Note S5 (Proposition 6) gives, for each fixed *k ≥* 0,

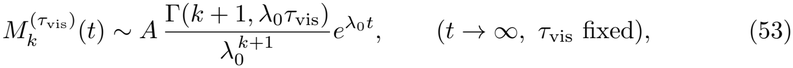

where Γ(*a, z*) denotes the upper incomplete gamma function. For the first two truncated moments, (53) gives

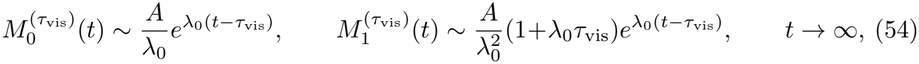

using Γ(1, *z*) = *e*^*−z*^ and Γ(2, *z*) = *e*^*−z*^(1 + *z*).

Their ratio gives

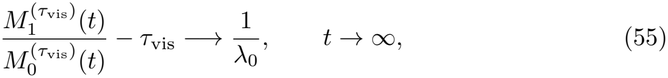

which also follows from the shift relation (51) and the limit (36) of the mean age of all lesions.

Once *λ*_0_ is known, (53) also yields an asymptotic expression for *A*. For each fixed *k ≥* 0,

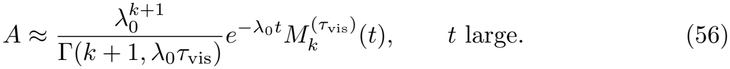

Thus, despite truncation at the detection threshold, the visible age moments retain information on both the asymptotic growth rate and amplitude of the metastatic population.

Figure 1 summarizes the formulation of Sections 2–4.

**Fig. 1:**
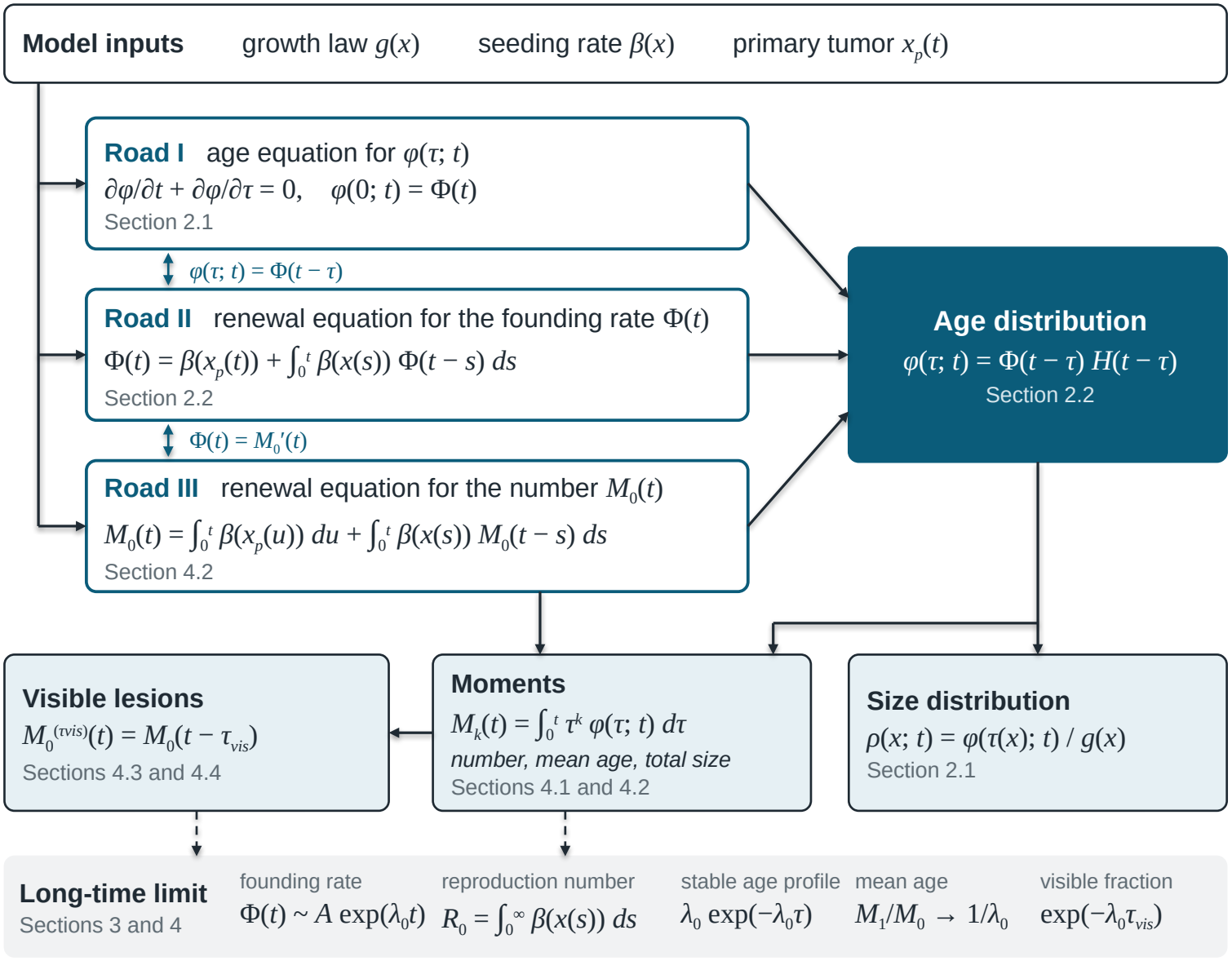
The model and its results in one picture. Three equivalent roads lead from the model inputs to the age distribution *ϕ*(*τ* ; *t*). Road I solves the age-structured equation (7) with the boundary condition (8). Road II solves the renewal equation (14) for the rate Φ at which new lesions are founded and uses *ϕ*(*τ* ; *t*) = Φ(*t− τ* )*H*(*t −τ* ). Road III solves the renewal equation (41) for the number of lesions 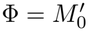; it also gives the moments directly. The age distribution gives the size distribution and the moments, and the number of visible lesions is the number of all lesions delayed by *τ*_vis_ (44). Dashed arrows lead to the long-time results.

## 5 Numerical investigation of the Gompertzian age-structured model

In this section we solve the model numerically and determine from what time, and with what error, the long-time formulas hold.

### 5.1 Parameter set and numerical schemes

#### Parameter set

We use the parameter set of earlier studies of the IKS model for hepatocellular carcinoma (Iwata et al. 2000; Barbolosi et al. 2009), with Gompertz growth and power-law metastatic emission (9)–(10):

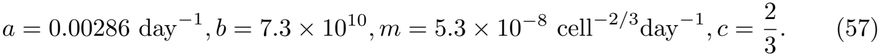

We use these published values as they are; we did not fit the model to any new data. The primary tumor and the metastatic lesions follow the same growth law, so that *x*_*p*_(*t*) = *x*(*t*), with *x*_*p*_(0) = *x*_0_ = 1. Time is counted from the first cell of the primary tumor.

For these parameters, *λ*_0_ = 5.903 *×* 10^*−*3^ day^*−*1^ (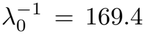 days) and *A* = 1.2167 *×* 10^*−*3^ day^*−*1^. Both are computed from the parameters alone, without solving the model in time: *λ*_0_ is the positive root of (31), found by Newton’s method, and *A* then follows from (22) (Supplementary Note S2.2).

In this model the number of lesions doubles every ln 2*/λ*_0_*≈* 117 days, although each lesion slows down as it grows: at its current growth rate a lesion of 10^6^ cells doubles in about 22 days and one of 10^10^ cells in about 122 days. The mean generation time of Section 3.2 is 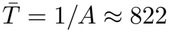 days, almost five times the long-time mean age of the lesions, 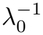. In the long run fewer than 1% of the lesions are older than 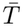, and they found about 45% of all new lesions.

#### Numerical schemes

We solve the model numerically using two approaches based on the equivalent age-structured and renewal formulations (Roads I and II of Fig. 1; Supplementary Note S3). The first method solves the transport equation (7) using an upwind scheme together with a trapezoidal approximation of the boundary integral. The second method applies the composite trapezoidal rule to the renewal equation (14) and obtains the age distribution from (12). Both use uniform age and time grids with the same step, Δ*τ* = Δ*t* = *h*. Lesion sizes are obtained by mapping the age nodes through the growth law *x*(*τ* ) in (11), so the size points are not uniformly spaced (see Supplementary Note S4).

With equal age and time steps, the first method reduces to the second: both compute Φ on the time grid from the same formula. Their agreement therefore provides an implementation consistency check rather than an independent measure of numerical accuracy.

#### Accuracy

To measure the discretization error of the schemes, we compared the computed Φ with values obtained independently by numerical inversion of the Laplace transform (18). This error is purely numerical: it comes only from solving the equations with a finite step *h*, not from the model itself, and it vanishes as *h→* 0. For steps from *h* = 1 to *h* = 1*/*32 day the error decreases as *h*^2^, the order of the trapezoidal rule; for *h* = 0.125 day the relative error at *t* = 6 years is 1.1 *×*10^*−*11^ (Supplementary Note S3.3, Table S1). All results below are computed with *h* = 0.125 day, for which the discretization error is negligible at the precision reported.

### 5.2 Transient, oscillatory and asymptotic regimes

The asymptotic law (21) holds for large *t*. In this subsection we determine how large *t* must be for the parameters (57), at accuracies of 1% and 10%; the roots, the oscillations and the regime times used below are computed in Supplementary Note S7.

The answer depends on the complex roots of 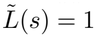: each pair of them adds to Φ an oscillation that dies out relative to 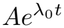. The oscillation that dies out most slowly comes from the pair *s*_1_ = *σ*_1_ *± iω*_1_, with *σ*_1_ = 3.43*×*10^*−*3^ and *ω*_1_ = 7.24 *×*10^*−*3^ day^*−*1^. Keeping only this oscillation gives

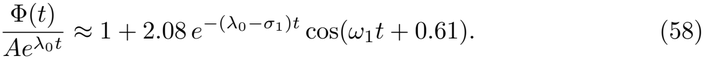

The second term on the right-hand side is the deviation of Φ from the asymptotic law. It oscillates with period 2*π/ω*_1_ *≈*868 days, and its amplitude, 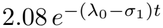, decreases tenfold about every 2.6 years.

Figure 2 compares (58) with Φ(*t*) computed from the renewal equation. For an accuracy of 1%, Φ(*t*) passes through three regimes:

**Fig. 2:**
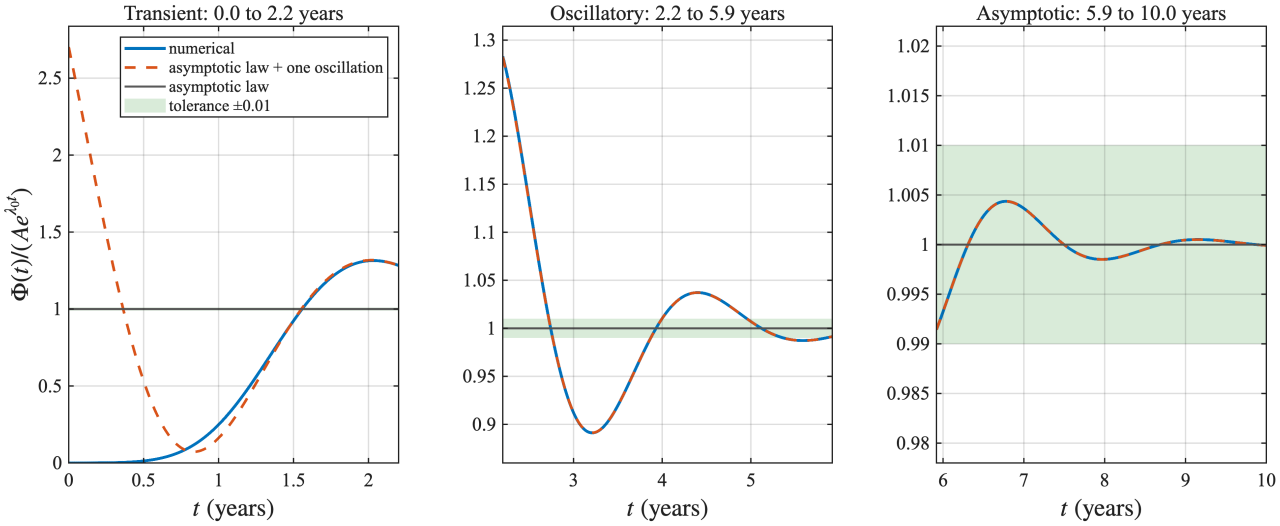
Three regimes of the birth flux. The two sides of Eq. (58) in three successive time intervals. “Numerical”: the left-hand side, 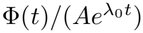, with Φ(*t*) computed from the renewal equation (second method of Section 5.1). “Asymptotic law + one oscillation”: the right-hand side. “Asymptotic law”: the line at 1. Band: 1 *±*0.01. Left (*transient regime*): the two sides differ at early times, when further oscillation terms contribute, and agree by its end. Middle (*oscillatory regime*): the two sides coincide; their oscillation about 1 exceeds the band. Right (*asymptotic regime*): both stay inside the band. The vertical scale differs between panels.

- a *transient regime*, up to 2.2 years, in which more than one oscillation term is needed: the term of the next pair of roots still exceeds 1% of that in (58);
- an *oscillatory regime*, from 2.2 to 5.9 years, in which the oscillation term of (58) is needed;
- the *asymptotic regime*, after 5.9 years, in which this oscillation term is below 1% and 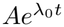 alone is accurate.

For an accuracy of 10% the two times are 1.1 and 3.4 years.

### 5.3 Age and size distributions

The asymptotic age profile 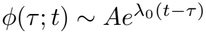 (21) holds for fixed *τ* as *t→ ∞* . In this subsection we determine, at a finite time *T*, which lesions it describes to within 1%, by age and by size. Figure 3 compares it with the age distribution at *T* = 3, 6 and 10 years; panel (B) shows the relative error

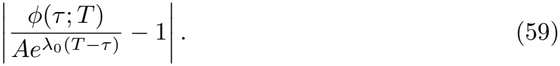

**Fig. 3:**
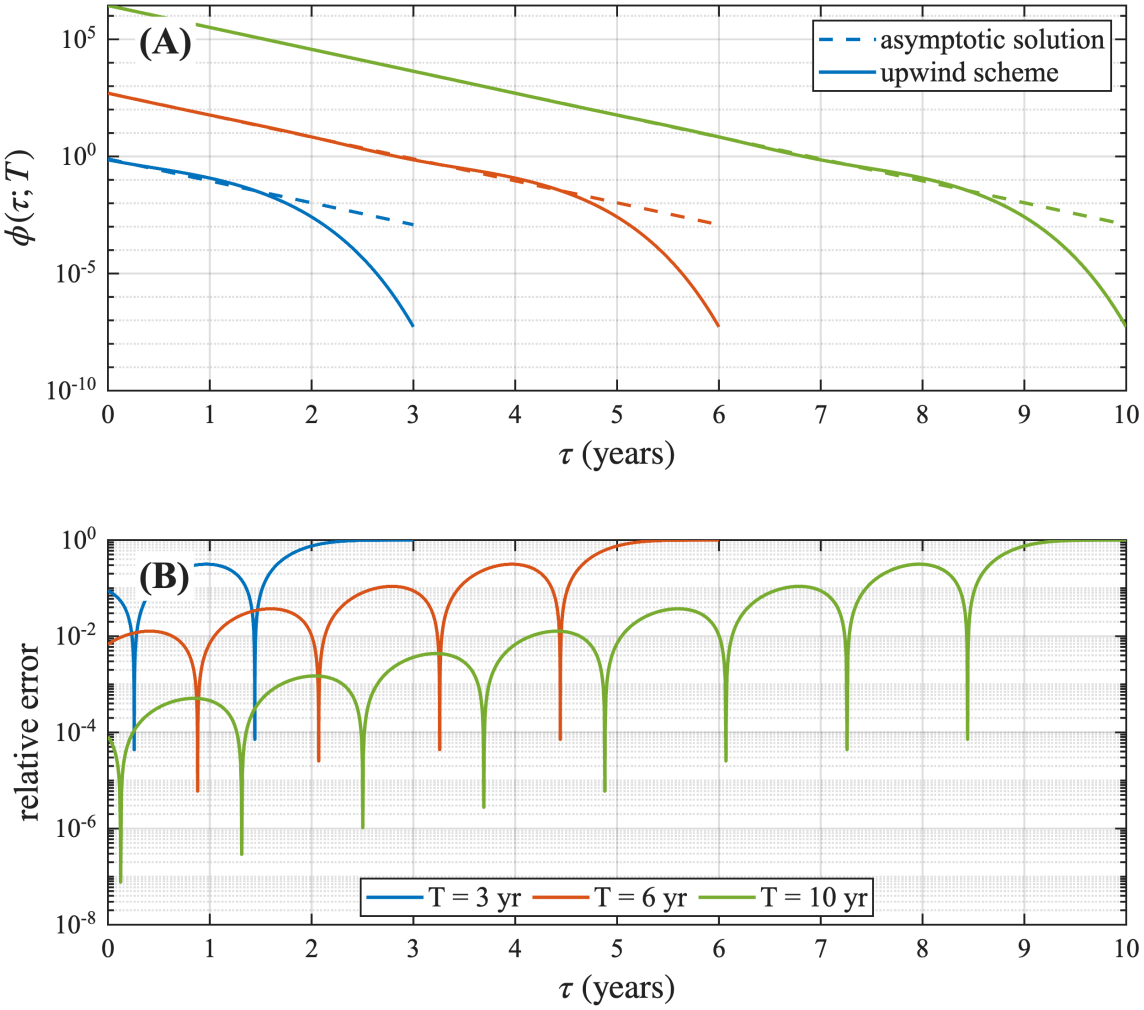
Age distribution and its asymptotic profile. (A) Age distribution *ϕ*(*τ* ; *T* ) computed from the renewal equation (solid) and asymptotic profile 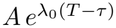 (dashed; Eq. (21)) at *T* = 3 years (blue), 6 years (orange) and 10 years (green), against lesion age *τ* . (B) Relative error (59) at the same times (log scale). The sharp minima are the ages at which the two curves of panel (A) cross. The error is close to one at *τ* = *T*.

For the youngest lesions (*τ* = 0) the error is 9%, 0.7% and 0.01% at the three times. For the oldest (*τ →T* ) it is close to one: the age distribution tends to Φ(0) = *m* =5.3*×*10^*−*8^ day^*−*1^, the asymptotic profile to *A* = 1.2*×* 10^*−*3^ day^*−*1^.

These errors follow from (12): lesions of age *τ* at time *T* were formed at time *T− τ*, and *ϕ*(*τ* ; *T* ) = Φ(*T− τ* ), so (59) is the deviation of Φ from the asymptotic law at the formation time (Section 5.2). Since this deviation stays below 1% after 5.9 years, the asymptotic profile is accurate to 1% for lesions younger than *T* − 5.9 years, for example younger than 4.1 years at *T* = 10 years.

Figure 4 shows the same comparison for the size distribution. A lesion of size *x* has age *τ* (*x*) (11), and by (6) the size distribution is *ρ*(*x*; *T* ) = *ϕ*(*τ* (*x*); *T* )*/g*(*x*). Its asymptotic profile is 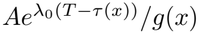 (Supplementary Note S2, Eq. (S15)). Both are the two age quantities of (59), at *τ* = *τ* (*x*), divided by the same factor *g*(*x*), which cancels in their ratio.

**Fig. 4:**
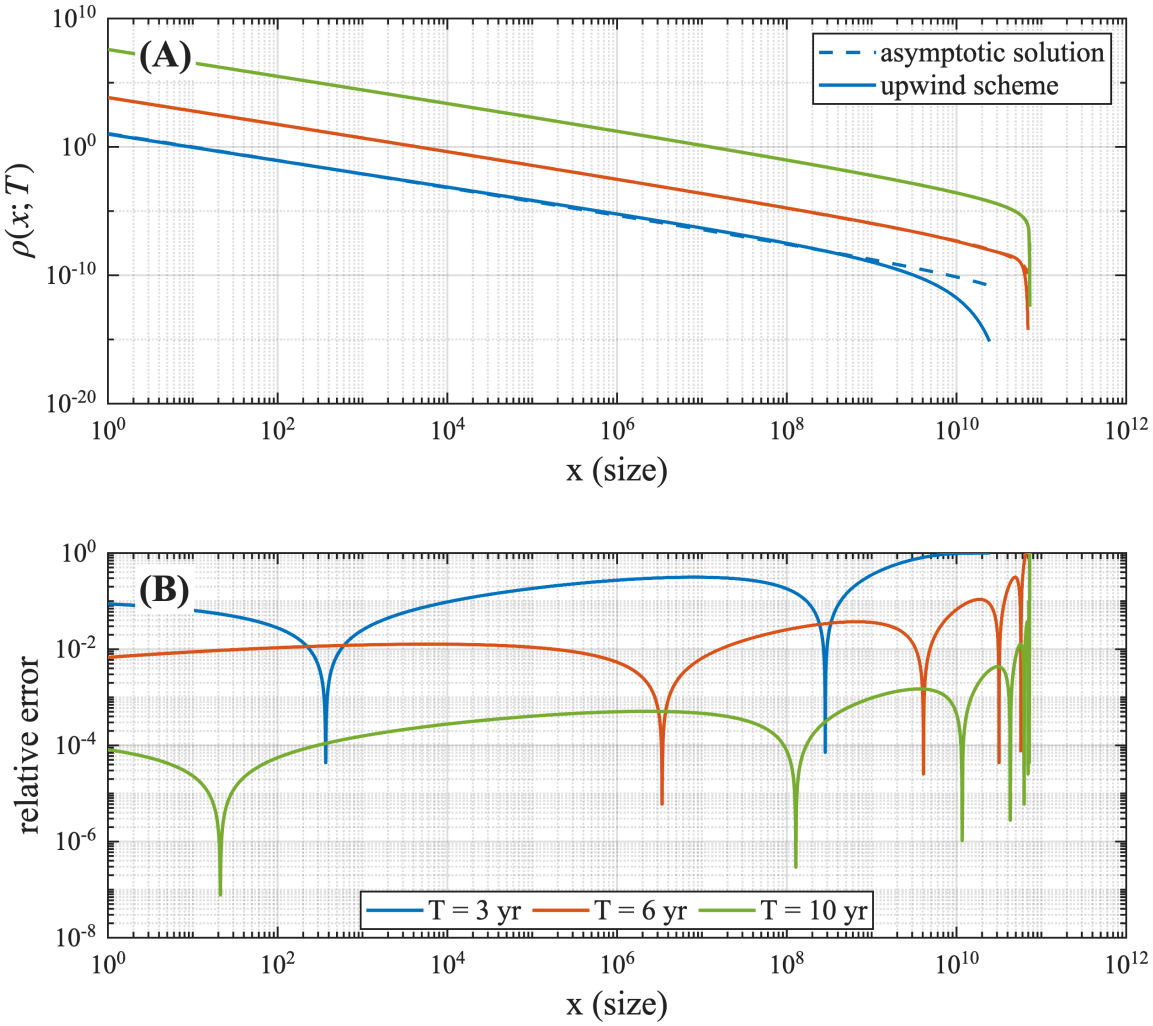
Size distribution and its asymptotic profile. (A) Size distribution *ρ*(*x*; *T* ) = *ϕ*(*τ* (*x*); *T* )*/g*(*x*) computed from the renewal equation (solid) and asymptotic size profile (dashed; Supplementary Eq. (S15)) at *T* = 3 years (blue), 6 years (orange) and 10 years (green), on log–log axes. (B) Relative error at the same times: that of Fig. 3(B) at the age *τ* (*x*).

The relative error at size *x* is therefore (59) at the age *τ* (*x*), and Fig. 4(B) shows the values of Fig. 3(B) with lesion size instead of age on the horizontal axis. The asymptotic size profile is accurate to 1% for the same lesions as the asymptotic age profile: at *T* = 10 years, the lesions smaller than 5 *×*10^10^ cells, the size reached at age 4.1 years. For the lesions of up to 10^9^ cells (about 1 cm^3^; Del Monte 2009) the error reaches 35% at *T* = 3 years and stays below 4% at *T* = 6 years. At the largest size, *x*(*T* ), reached by the oldest lesions, the error is close to one at every *T* .

Without lesion loss, the number of lesions in the IKS model grows without bound (35); the profiles at 10 years therefore show the mathematical limit and do not describe a physiological state.

### 5.4 Estimating *λ*_0_ and *A* from the full moments

The limits (37) and (38) give *λ*_0_ and *A* from the moments only as *t→∞* ; in this subsection we determine from what time they can be used as estimates. Figure 5 shows the ratios of successive moments (37) and the scaled moments (38) for *k* = 0, …, 3, together with their limits 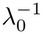 and *A* (Section 5.1). The moments are integrals of Φ (see (33) and (12)), so the curves oscillate about their limits as Φ does (Section 5.2); the oscillation is weaker for larger *k*. The ratios stay within 10% of 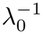 from 2.7 to 4.2 years on, depending on *k* (Table 1), and the scaled moments stay within 10% of *A* from 2.5 to 3.8 years on. For an accuracy of 1% these times are 5.0 to 6.1 years and 4.6 to 5.5 years. They are close to the start of the asymptotic regime of Φ: 3.4 years for 10% and 5.9 years for 1%. After seven years all differences are below 0.3%.

**Table 1:** Times to accuracy of the moment identities. Times from which the ratios (37) stay within 10% or 1% of 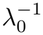, and the scaled moments (38) within 10% or 1% of *A* (Fig. 5).

|  | ratio (37) |  | scaled moment (38) |  |
| *k* | time to 10% (years) | time to 1% (years) | time to 10% (years) | time to 1% (years) |
|---|---|---|---|---|
| 0 | 2.7 | 5.0 | 2.8 | 5.2 |
| 1 | 3.2 | 5.3 | 2.5 | 4.6 |
| 2 | 3.7 | 5.7 | 3.1 | 5.0 |
| 3 | 4.2 | 6.1 | 3.8 | 5.5 |

**Fig. 5:**
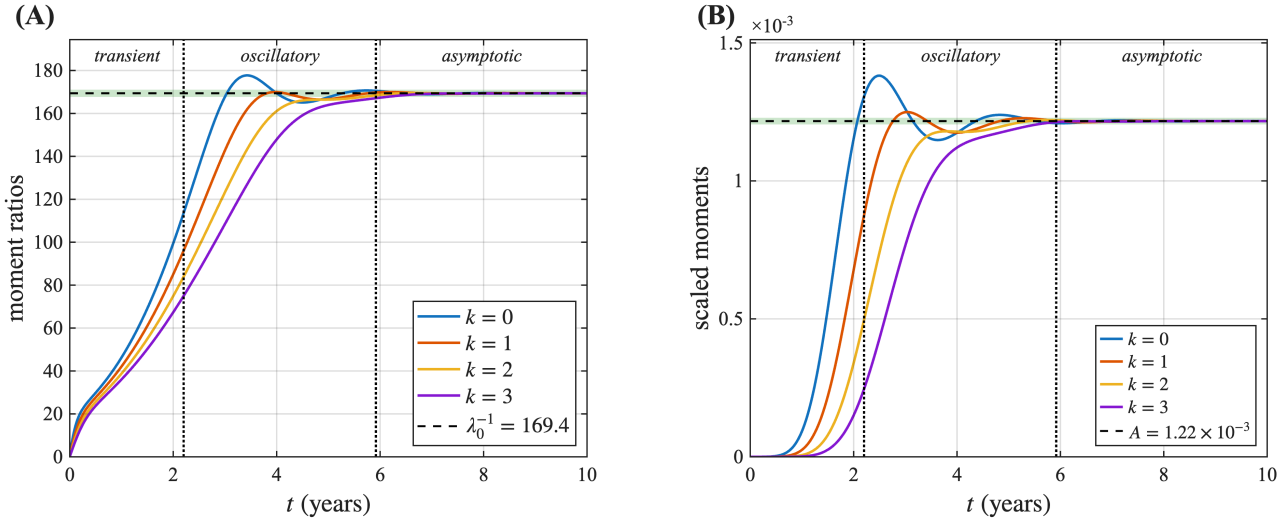
Moment asymptotics. **(A)** Ratios of successive full moments, *M*_*k*+1_(*t*)*/*((*k* + 1)*M*_*k*_(*t*)), in days, for *k* = 0, 1, 2, 3; by (37) they tend to 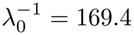 days (dashed line). The curve *k* = 0 is the mean age *M*_1_(*t*)*/M*_0_(*t*). **(B)** Scaled moments 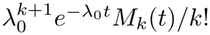, in day^*−*1^, for *k* = 0, 1, 2, 3; by (38) they tend to *A* = 1.22 *×*10^*−*3^ day^*−*1^ (dashed line). In both panels, band: the limit *±*1%. Dotted lines: the times, 2.2 and 5.9 years, that separate the transient, oscillatory and asymptotic regimes of Φ (Section 5.2).

### 5.5 Mean age of the visible lesions

In this subsection we test the estimate of *λ*_0_ from the visible lesions alone (55), for three detection thresholds. Converting the measured sizes of the visible lesions into ages requires the growth law, which we take as known.

Figure 6 shows the mean age of the visible lesions, 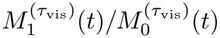, for *x*_vis_ = 10^7^, 10^8^ and 10^9^ cells, together with the mean age of all lesions, *M*_1_(*t*)*/M*_0_(*t*). The visible moments are computed from their definition (46), so the figure also checks the shift relation (51): each visible curve is the curve of all lesions shifted by *τ*_vis_ along both axes.

**Fig. 6:**
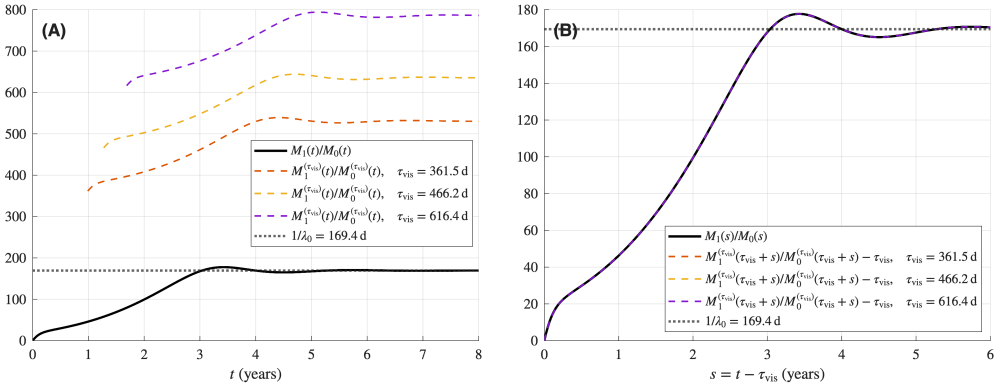
Mean age of the visible lesions. Mean age of all lesions, *M*_1_(*t*)*/M*_0_(*t*) (solid), and of the visible lesions, 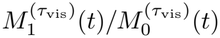 (dashed), for *x*_vis_ = 10^7^, 10^8^ and 10^9^ cells, in days. Each dashed curve starts at *t* = *τ*_vis_. Dotted line: 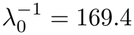 days.

Table 2 gives, for each threshold, the long-time fraction of visible lesions, the limit of their mean age, and the times to 10% and 1% accuracy of the estimate (Section 5.4). At the threshold of 10^9^ cells the visibility age is 616 days, about 1.7 years, and the long-time visible fraction is 0.026: about 37 lesions lie below detection for every lesion that is seen. By the shift relation, each of these times is the time for all lesions plus *τ*_vis_. Values at fixed times can mislead: at 2, 4 and 6 years after *τ*_vis_ the estimate equals 99.5, 169.4 and 170.4 days for every threshold, which differ from 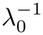 by 41%, 0.01% and 0.6%; the small difference at 4 years is a crossing of the limit by the oscillation of Section 5.2, not convergence. The visible lesions thus give 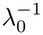 to within 10% after 3.7 to 4.4 years and to within 1% after 6.0 to 6.7 years. In short, the detection threshold does not change what the mean age tells us about *λ*_0_; it only delays this information by *τ*_vis_.

**Table 2:** Visible lesions. For each detection threshold *x*_vis_: visibility age *τ*_vis_; long-time fraction of visible lesions, 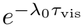 (45); limit of their mean age, 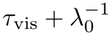 (55); and the times to 10% and 1% accuracy, after which their mean age minus *τ*_vis_ stays within 10% or 1% of 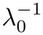. The row *x*_vis_ = 1 (*τ*_vis_ = 0) is the full population.

| *x*<sub>vis</sub><br>(cells) | *τ*<sub>vis</sub><br>(days) | *e*<sup>−*λ*<sub>0</sub>*τ*<sub>vis</sub></sup> | *τ*<sub>vis</sub> + *λ*<sub>0</sub><sup>−1</sup><br>(days) | time to 10%<br>(years) | time to 1%<br>(years) |
|---|---|---|---|---|---|
| 1 | 0 | 1 | 169.4 | 2.7 | 5.0 |
| 10<sup>7</sup> | 361.5 | 0.118 | 530.9 | 3.7 | 6.0 |
| 10<sup>8</sup> | 466.2 | 0.064 | 635.6 | 4.0 | 6.3 |
| 10<sup>9</sup> | 616.4 | 0.026 | 785.8 | 4.4 | 6.7 |

## 6 Concluding Remarks

The formulation of the IKS model in terms of lesion age is mathematically equivalent to the original formulation in terms of size as long as all lesions follow the same growth law and their size increases strictly with age (Fig. 1).

This extends the integral formulation of Hartung (2015) and our previous generation-by-generation analysis (Gavriliadis et al. 2026). The long-time growth rate, the age and size distributions, the reproduction number and the moments of the lesion population follow from the renewal equation for the founding rate, and so does the exact delay between the visible lesions and all lesions. Repeated counts of visible lesions are enough to estimate *λ*_0_ in the long run, whereas the ratio of invisible to visible lesions also needs the growth curve of a single lesion. The results rest on a simple model: all lesions grow and seed by the same laws independently of one another, and none dies or becomes dormant; this is why the reproduction number is infinite and the number of lesions grows without limit. The model gives the expected number of lesions. Seeding is a chance event, so a patient with the same growth and seeding rates can carry more or fewer lesions than expected, and the relative difference is largest early on, while fewer than one lesion is expected (Hanin et al. 2006; Michor et al. 2006). For the parameters of Section 5.1 this phase lasts about 1.3 years, until the primary tumor has about 1.4*×* 10^8^ cells, before it reaches the detection size of 10^9^ cells.

Data question some of these assumptions (Baratchart et al. 2015; Bilous et al. 2019). Detection is treated as occurring at a fixed size, whereas in practice it is gradual and depends on the imaging method and the organ. The numbers come from one parameter set, estimated for one patient with hepatocellular carcinoma (Iwata et al. 2000), and for these parameters the long-time formulas apply only years after the primary tumor has become detectable. At three years, for example, the exact relation (44) gives a visible fraction of about 0.007 for a threshold of 10^9^ cells, four times smaller than the long-time value of 0.026. At clinically relevant times the exact relations should therefore be used, and the results do not yet allow the metastases of an individual patient to be counted from a scan. The above-mentioned assumptions can be easily relaxed. Possible extensions of the present model include variable metastatic emission and growth rates and the incorporation of treatment options. The parameters of these extensions can be calibrated using either *in vivo* (mouse or zebrafish) studies or longitudinal clinical data.

## Statements and Declarations

### Author contributions

**Panagiotis Gavriliadis:** Writing – original draft, Methodology, Software, Conceptualization. **Georgios Lolas:** Writing – original draft, Methodology, Funding acquisition. **Themis Matsoukas:** Writing – original draft, Methodology.

### Data availability

No new data were generated or analyzed in this study. All numerical results can be reproduced from the model equations and the parameter values in Eq. (57).

### Code availability

The MATLAB programs that implement the age-structured PDE scheme and the renewal solver will be made available on GitHub when the paper is published.

### Supplementary information

Additional derivations, numerical schemes, size-moment identities, notation, and supplementary figures are provided in Online Resource 1.

