## Supplementary Material 1 for "Age, renewal, and visibility in metastatic spread"


#### 1 Supplementary Note S1: From size distribution $\rho(x;t)$ to age distribution $\phi(\tau;t)$

The formulation below assumes: (A1) $g \in C^1([x_0, x_{\max}))$ and $g(x) > 0$ on this size domain; (A2) $\beta \geq 0$ is locally integrable; (A3) no metastases are present at the initial time, unless stated otherwise; and (A4) $x_0 > 0$ is the common size assigned to a newly created metastatic lesion. We further assume that $\int_{x_0}^{x_{\max}} du/g(u) = +\infty$, so that a lesion does not reach the upper endpoint of the size domain in finite time. Each size $x \in [x_0, x_{\max})$ then corresponds to a unique age $\tau \geq 0$, and vice versa, where age is the time elapsed since the lesion was formed at size $x_0$.

In the Gompertz examples, $x_{\max} = b$ and the integral condition is satisfied. Lesion size is expressed as the number of cells, with the initial size set to one cell ($x_0 = 1$) and $b$ denoting the limiting size (carrying capacity).

Under these assumptions, the change of variables preserves lesion number and gives equivalent size and age descriptions. The renewal equation can then be obtained from the age-structured formulation.

##### 1.1 Size structured transport law

The metastatic population obeys the conservation law

$$\frac{\partial \rho(x;t)}{\partial t} + \frac{\partial}{\partial x}(g(x)\,\rho(x;t)) = 0, \quad x_0 < x < x_{\max}, \;\; t > 0. \tag{S1}$$

where $g(x)$ is the growth function (e.g., the Gompertz function) and $x_0$ is the size at birth (e.g., $x_0 = 1$).

##### 1.2 Size–age change of variables

We define the age $\tau$ that a tumor of size $x$ possesses at time $t$ by

$$\tau(x) = \int_{x_0}^{x} \frac{1}{g(u)}\,du. \tag{S2}$$

In other words, $\tau(x)$ is the time a lesion needs to grow from the initial size $x_0$ to the size $x$ under the growth law $g$. Since $g > 0$, the map $x \to \tau$ is strictly increasing, so its inverse $x = x(\tau)$ exists. Differentiation gives

$$\frac{d\tau}{dx} = \frac{1}{g(x)}\;, \qquad \frac{dx}{d\tau} = g(x). \tag{S3}$$

##### 1.3 Definition of the age distribution

Conservation of lesion number under the change of variables ($\phi\,d\tau = \rho\,dx$) yields

$$\phi(\tau;t) = \rho(x(\tau),t)\,\frac{dx}{d\tau} = \rho(x(\tau),t)\,g(x(\tau)), \tag{S4}$$

hence

$$\rho(x;t) = \frac{\phi(\tau(x);t)}{g(x)}. \tag{S5}$$

#### 1.4 Deriving the age structured PDE

We now compute derivatives of $\phi(\tau;t)$ using the chain rule applied to (S4). First, differentiating $\phi$ with respect to time $t$:

$$\frac{\partial}{\partial t}\,\phi(\tau;t) = g(x(\tau))\,\frac{\partial}{\partial t}\,\rho(x(\tau);t), \tag{S6}$$

Second, differentiating $\phi$ with respect to age $\tau$:

$$\frac{\partial}{\partial \tau}\,\phi(\tau;t) = g'(x(\tau))\,g(x(\tau))\,\rho(x(\tau);t) + [g(x(\tau))]^2\,\frac{\partial}{\partial x}\rho(x(\tau);t). \tag{S7}$$

Evaluating (S1) at $x = x(\tau)$ and expanding the size-structured PDE ($\partial_x(g\rho) = g'\rho + g\,\partial_x\rho$) we obtain:

$$\frac{\partial}{\partial t}\rho(x(\tau);t) = -\,g'(x(\tau))\,\rho(x(\tau);t) - g(x(\tau))\,\frac{\partial}{\partial x}\rho(x(\tau);t). \tag{S8}$$

Substituting Eq. (S8) into Eq. (S6) and adding to (S7) yields the simple transport equation in age-time:

$$\frac{\partial}{\partial t}\,\phi(\tau;t) + \frac{\partial}{\partial \tau}\,\phi(\tau;t) = 0, \tag{S9}$$

meaning that the tumor population ages at unit speed.

#### 1.5 Transformation of the boundary condition

Suppose the size boundary at birth $x = x_0$ is

$$g(x_0)\,\rho(x_0,t) = \beta(x_p(t)) + \int_{x_0}^{x_{\max}} \beta(x)\,\rho(x,t)\,dx, \tag{S10}$$

with primary size $x_p(t)$ and metastatic emission rate $\beta(x)$. When no metastases are present at $t = 0$, a metastatic lesion observed at time $t$ cannot be older than $t$. Therefore, its age satisfies $0 \leq s \leq t$, and its size lies between $x_0$ and $x(t)$, where $x(t)$ is the size reached after growing from $x_0$ for time $t$. If the primary tumor follows the same growth law and also starts from $x_0$ at $t = 0$, then $x(t) = x_p(t)$.

Using Eq. (S5) and $dx/d\tau = g(x)$, and noting that $\rho(x,t) = 0$ for $x > x_{\max}$, the metastatic source term becomes

$$\int_{x_0}^{x_{\max}} \beta(x)\,\rho(x,t)\,dx = \int_0^t \beta(x(s))\,\phi(s,t)\,ds. \tag{S11}$$

Moreover, by (S4),

$$g(x_0)\rho(x_0,t) = \phi(0,t).$$

Hence the boundary condition becomes

$$\phi(0,t) = \beta(x_p(t)) + \int_0^t \beta(x(s))\,\phi(s,t)\,ds, \qquad t > 0. \tag{S12}$$

Conversely, if $\phi$ solves the age-structured equation and $\rho(x,t) = \phi(\tau(x),t)/g(x)$, the same change of variables in reverse recovers the size-structured density and boundary condition. Thus the age model is an equivalent coordinate representation of the IKS system under the stated assumptions, rather than a different biological model.

##### 1.6 Initial condition

Initially, there are no metastatic tumors:

$$\phi(\tau; 0) = 0, \qquad \tau \geq 0. \tag{S13}$$

##### 1.7 Well-posedness of the renewal representation

Set $L(t) = \beta(x(t))$ and $L_p(t) = \beta(x_p(t))$. The boundary flux $\Phi(t) = \phi(0; t)$ satisfies

$$\Phi(t) = L_p(t) + \int_0^t L(s)\Phi(t - s)\, ds. \tag{S14}$$

This is a linear Volterra renewal equation. If $L, L_p \in L^1(0, T)$ for every finite $T > 0$, then (S14) has a unique solution $\Phi \in L^1(0, T)$ on each interval $[0, T]$. If $L_p$ is continuous, then $\Phi$ is continuous on $[0, T]$; if $L \geq 0$ and $L_p \geq 0$, then $\Phi \geq 0$ (see, e.g., Gripenberg et al., 1990). As in the main text (Section 2.2), the age density is $\phi(\tau; t) = \Phi(t - \tau)H(t - \tau)$. Setting $t = 0$ in (S14) gives $\Phi(0) = L_p(0)$, whereas the initial condition gives $\phi(0; 0) = 0$. The boundary and initial data thus disagree at the corner $(\tau, t) = (0, 0)$, and the age density jumps by $L_p(0)$ across the characteristic $\tau = t$ that starts there. The jump does not affect any integral quantity.

#### 2 Supplementary Note S2: Alternative derivations of asymptotic behavior

##### 2.1 From the IKS size asymptotics to the age profile

In this subsection and the following amplitude calculation, the primary and metastatic lesions share the same growth trajectory from the same initial size, so $L_p = L$. The explicit amplitude below relies on this additional condition. We can deduce the large-time behavior of the age distribution $\phi(\tau; t)$ by applying the age–size transformation to the known asymptotics of the IKS size-structured model (Iwata et al., 2000); a rigorous analysis of these asymptotics is given by Devys et al. (2009).

Specifically, for Gompertz growth and power-law emission, the metastatic size distribution satisfies, as $t \to \infty$,

$$\rho(x; t) \;\sim\; \frac{a}{m b^c \ln(b)} \, \frac{1}{\tilde{c}(\lambda_1)} \, e^{a\lambda_1 t} \, \frac{1}{x} \left(1 - \frac{\ln(x)}{\ln(b)}\right)^{\lambda_1 - 1}, \tag{S15}$$

where

$$\tilde{c}(\lambda_1) = \sum_{n=0}^{\infty} \frac{(-c \ln b)^n}{n!\,(\lambda_1 + n)^2}, \tag{S16}$$

and $\lambda_1 > 0$ is the unique solution of

$$\frac{a}{m}\, \lambda_1 = F(1, \lambda_1 + 1, c \ln b), \tag{S17}$$

with $F(p, q, z)$ the confluent hypergeometric function of Kummer (Abramowitz and Stegun, 1964, Eq. (13.1.2)),

$$F(p, q, z) = \sum_{n=0}^{\infty} \frac{p(p + 1) \cdots (p + n - 1)\, z^n}{q(q + 1) \cdots (q + n - 1)\, n!}. \tag{S18}$$

For the Gompertz growth law $g(x) = ax \ln(b/x)$ the age–size map and growth rate along characteristics are

$$x(\tau) = b^{\,1 - e^{-a\tau}}, \qquad g(x(\tau)) = a\, b^{\,1 - e^{-a\tau}} e^{-a\tau} \ln(b). \tag{S19}$$

Combining Eqs. (S15) and (S19) under $\phi(\tau;t) = g(x(\tau))\,\rho(x(\tau);t)$ yields

$$\phi(\tau;t) \;\sim\; \frac{a^2}{mb^c\,\tilde{c}(\lambda_1)}\, e^{a\lambda_1(t-\tau)}, \quad \text{as } t \to \infty, \tag{S20}$$

which shows that the age distribution becomes asymptotically exponential in $\tau$ with decay rate $a\lambda_1$, i.e. the same exponent as in the size-structured system. In the notation of the main text, the Malthusian rate is

$$\lambda_0 = a\,\lambda_1, \qquad A = \frac{a^2}{mb^c\,\tilde{c}(\lambda_1)}. \tag{S21}$$

#### 2.2 The exponent $\lambda_1$ and amplitude $A$: from Euler–Lotka to Kummer

We now re-derive the characteristic exponent and amplitude directly from the Euler–Lotka condition in the age–renewal formulation and we show that they coincide with (S17) and (S20).

For Gompertz growth $g(x) = ax\ln(b/x)$ and power–law emission $\beta(x) = mx^c$, the age–size map is

$$x(\tau) = b^{\,1-e^{-a\tau}}, \qquad \beta(x(\tau)) = m(x(\tau))^c = m\,b^c\,e^{-c\ln b\,e^{-a\tau}}. \tag{S22}$$

Recalling that $L(t) = \beta(x(t)) = m\,b^c\,e^{-c\ln b\,e^{-at}}$, its Laplace transform may be written either in the incomplete–gamma form derived in Supplementary Note S2.3 or, equivalently, via the power–series expansion of the exponential. Using the latter,

$$\begin{aligned}
\tilde{L}(s) &= \int_0^\infty e^{-st} L(t)\,dt = mb^c \int_0^\infty e^{-st}\,e^{-c\ln b\,e^{-at}}\,dt \\
&= mb^c \int_0^\infty e^{-st} \sum_{n=0}^\infty \frac{(-c\ln b\,e^{-at})^n}{n!}\,dt \\
&= mb^c \sum_{n=0}^\infty \frac{(-c\ln b)^n}{n!} \int_0^\infty e^{-(s+an)t}\,dt \\
&= mb^c \sum_{n=0}^\infty \frac{(-c\ln b)^n}{n!\,(s+an)} \\
&= \frac{mb^c}{a} \sum_{n=0}^\infty \frac{(-c\ln b)^n}{n!\,(\frac{s}{a}+n)},
\end{aligned} \tag{S23}$$

where in the second equality we used the power-series expansion of the exponential function (Abramowitz and Stegun, 1964, Eq. (4.2.1)).

##### 2.2.1 The exponent $\lambda_0$

The Euler–Lotka characteristic equation is $\tilde{L}(\lambda_0) = 1$, with $\lambda_0 > 0$ the Malthusian parameter. Writing $\lambda_0 = a\lambda_1$ and imposing $\tilde{L}(a\lambda_1) = 1$ gives

$$\frac{a}{mb^c} = \sum_{n=0}^\infty \frac{(-c\ln b)^n}{n!\,(\lambda_1+n)}. \tag{S24}$$

Using the identity (Abramowitz and Stegun, 1964, Eq. (13.1.2))

$$\sum_{n=0}^\infty \frac{z^n}{n!\,(\lambda+n)} = \frac{1}{\lambda}\,F(\lambda,\lambda+1,z), \tag{S25}$$

we obtain

$$\frac{a}{mb^c}\,\lambda_1 = F(\lambda_1,\lambda_1+1,-c\ln b). \tag{S26}$$

Applying Kummer's transformation (Abramowitz and Stegun, 1964, Eq. (13.1.27)),

$$F(p, q, z) = e^z F(q - p, q, -z),$$

with $p = \lambda_1$, $q = \lambda_1 + 1$ and $z = -c \ln b$, yields

$$F(\lambda_1, \lambda_1 + 1, -c \ln b) = b^{-c} \, F(1, \lambda_1 + 1, c \ln b). \tag{S27}$$

Substituting (S27) into (S26) and multiplying by $b^c$ gives

$$\frac{a}{m} \, \lambda_1 = F(1, \lambda_1 + 1, c \ln b), \tag{S28}$$

which is precisely the relation (S17). Thus the dominant pole of the renewal formulation coincides with the exponent $\lambda_1$ identified in the size-structured model, and $\lambda_0 = a\lambda_1$.

##### 2.2.2 The amplitude $A$

For the amplitude, recall that the Laplace solution of the renewal equation has the form

$$\tilde{\Phi}(s) = \frac{\tilde{L}_p(s)}{1 - \tilde{L}(s)},$$

so a simple pole at $s = \lambda_0$ gives the asymptotic amplitude

$$A = -\frac{\tilde{L}_p(\lambda_0)}{\tilde{L}'(\lambda_0)}.$$

When the primary and metastatic emission histories coincide, i.e. $\beta(x_p(t)) \equiv \beta(x(t))$, we have $\tilde{L}_p(s) \equiv \tilde{L}(s)$. Since $\tilde{L}(\lambda_0) = 1$, it follows that

$$A = -\frac{1}{\tilde{L}'(\lambda_0)}. \tag{S29}$$

Differentiating (S23) gives

$$\tilde{L}'(s) = -\frac{mb^c}{a^2} \sum_{n=0}^{\infty} \frac{(-c \ln b)^n}{n! \, (\frac{s}{a} + n)^2}. \tag{S30}$$

Evaluating at $s = a\lambda_1$,

$$\tilde{L}'(a\lambda_1) = -\frac{mb^c}{a^2} \sum_{n=0}^{\infty} \frac{(-c \ln b)^n}{n! \, (\lambda_1 + n)^2} = -\frac{mb^c}{a^2} \, \tilde{c}(\lambda_1), \tag{S31}$$

and thus

$$A = -\frac{1}{\tilde{L}'(a\lambda_1)} = \frac{a^2}{mb^c \, \tilde{c}(\lambda_1)}. \tag{S32}$$

For $a = 0.00286 \text{ day}^{-1}$, $b = 7.3 \times 10^{10}$, $m = 5.3 \times 10^{-8}$ and $c = 2/3$, numerical evaluation of (S28)–(S32) gives $\lambda_1 = 2.06405298$, $\lambda_0 = 0.00590319152 \text{ day}^{-1}$, $\lambda_0^{-1} = 169.3999$ days and $A = 1.21667 \times 10^{-3} \text{ day}^{-1}$. These values are obtained directly from equations (S28)–(S32). The other roots of $\tilde{L}(s) = 1$, which determine how fast this limit is reached, are given in Supplementary Note S7.

##### 2.3 Laplace transform of the Gompertz emission kernel

For completeness we derive the explicit Laplace transform of the Gompertzian emission kernel used in Section 3.4. In the Gompertz–emission setting

$$x(t) = b^{1-e^{-at}}, \qquad \beta(x(t)) = m\,x(t)^c,$$

with $a > 0$, $b > 1$, $m > 0$ and $c \in (0, 1]$, the age–dependent emission rate is

$$L(t) = \beta(x(t)) = m\,b^c\,\exp(-c\ln b\,e^{-at}).$$

Its Laplace transform $\tilde{L}(s) := \int_0^\infty e^{-st}\,L(t)\,dt$ admits a closed form in terms of the lower incomplete gamma function. Using the change of variables

$$u = c\ln b\,e^{-at} \quad \Longrightarrow \quad t = -\frac{1}{a}\ln\!\left(\frac{u}{c\ln b}\right), \qquad dt = -\frac{1}{au}du,$$

we have

$$e^{-st} = \left(\frac{u}{c\ln b}\right)^{s/a},$$

and therefore

$$\begin{aligned}
\tilde{L}(s) &= m\,b^c \int_0^\infty \exp(-st - c\ln b\,e^{-at})\,dt \\
&= \frac{m\,b^c}{a}\,(c\ln b)^{-s/a} \int_0^{c\ln b} u^{s/a-1}e^{-u}\,du.
\end{aligned}$$

Introducing the lower incomplete gamma function

$$\gamma(\alpha, z) := \int_0^z u^{\alpha-1}e^{-u}\,du,$$

we obtain

$$\tilde{L}(s) = \frac{m\,b^c}{a}\,(c\ln b)^{-s/a}\,\gamma\!\left(\frac{s}{a},\, c\ln b\right). \tag{S33}$$

This is the incomplete-gamma representation used in the main text, valid for $\operatorname{Re} s > 0$.

#### 3 Supplementary Note S3: Numerical schemes

##### 3.1 Numerical scheme for the age-structured PDE

The transport equation (S9) with boundary condition (S12) is integrated numerically on a uniform $(\tau; t)$ mesh as follows. Consider a fixed time interval $[0, T]$ and a constant time step $h$. Define the uniform mesh for the time interval as

$$h = T/N, \quad t_n = nh, \; n = 0, 1, \ldots, N, \tag{S34}$$

with the same constant step for the age variable:

$$\tau_j = jh, \; j = 0, 1, \ldots, N, \quad \Delta\tau = \Delta t = h. \tag{S35}$$

Let $\phi_j^n$ denote the numerical approximation to the solution $\phi(\tau_j; t_n)$. Additionally, we precompute for $j = 0, 1, \ldots, N$:

$$x_j = b^{1-e^{-a\tau_j}}, \qquad \beta_j = m\,x_j^c. \tag{S36}$$

The integral term in the boundary condition is approximated by the trapezoidal rule, as described in Algorithm 1.

***Algorithm 1: Age-structured PDE scheme***

**Input:** final time $T$; number of steps $N$; parameters $a, b, m, c$; primary tumor trajectory $\{x_p(t_n)\}_{n=0}^N$

**Mesh:** $h = T/N$; $t_n = nh$, $\tau_j = jh$ for $0 \le n, j \le N$

**Precompute:** $x_j = b^{1-e^{-a\tau_j}}$, $\beta_j = m x_j^c$, $L_p^n = \beta(x_p(t_n))$

**Initialization:** $\phi_0^0 = L_p^0$; $\phi_j^0 = 0$ for $j = 1, \ldots, N$

**For** $n = 0, \ldots, N-1$ **do**

**(i)** Interior update (upwind): $\phi_{j+1}^{n+1} = \phi_j^n$ for $j = 0, \ldots, n$

**(ii)** Boundary update: $\phi_0^{n+1} = \dfrac{L_p^{n+1} + h\left[\sum_{j=1}^{n} \beta_j \, \phi_j^{n+1} + \frac{1}{2}\beta_{n+1} \, \phi_{n+1}^{n+1}\right]}{1 - \frac{h}{2}\beta_0}$

**Output:** $\{\phi_j^n\}_{0 \le j,n \le N}$

#### 3.2 Renewal solver

We use the same mesh as (S34)–(S35). We precompute for $n = 0, 1, \ldots, N$:

$$L^n \equiv L(t_n) = \beta(x(t_n)), \qquad L_p^n \equiv L_p(t_n) = \beta(x_p(t_n)). \tag{S37}$$

Let $\Phi^n \approx \Phi(t_n)$ and $\phi_j^n \approx \phi(\tau_j; t_n)$ denote the numerical approximations to $\Phi$ and $\phi$.

***Algorithm 2: Renewal solver***

**Input:** final time $T$; number of steps $N$; emission sequences $\{L^n\}_{n=0}^N$, $\{L_p^n\}_{n=0}^N$

**Mesh:** $h = T/N$; $t_n = nh$ for $0 \le n \le N$

**Initialization:** $\Phi^0 = L_p^0$; $\phi_0^0 = \Phi^0$ and $\phi_j^0 = 0$ for $j \ge 1$

**For** $n = 1, \ldots, N$ **do**

**(i)** Renewal update: $\Phi^n = \dfrac{L_p^n + h \sum_{j=1}^{n-1} L^j \, \Phi^{n-j} + \frac{h}{2} L^n \Phi^0}{1 - \frac{h}{2} L^0}$

**(ii)** Age-profile reconstruction:

$\phi_0^n = \Phi^n$<br>
$\phi_j^n = \Phi^{n-j}$ for $1 \le j \le n$<br>
$\phi_j^n = 0$ for $j > n$

**Output:** $\{\Phi^n\}_{n=0}^N$ and $\{\phi_j^n\}_{0 \le j,n \le N}$

*Remark.* When $\Delta\tau = \Delta t = h$, the interior upwind step shifts nodal values exactly along the characteristics, giving $\phi_j^n = \Phi^{n-j}$ for $0 \le j \le n$. With the same initialization and quadrature for the birth integral, substituting this identity into Algorithm 1 yields Algorithm 2.

#### 3.3 Accuracy of the renewal solver

With $\Delta\tau = \Delta t = h$, Algorithm 1 reduces to Algorithm 2 (Remark above), so both have the error of the trapezoidal rule, which is of second order. As an independent reference, we inverted the Laplace transform $\tilde{\Phi} = \tilde{L}/(1 - \tilde{L})$ (main text, Eq. (18)), with $\tilde{L}$ in the Kummer form (S67), by the methods of Talbot (1979) and de Hoog et al. (1982). Table S1 gives the relative error of Algorithm 2: it decreases as $h^2$ and, for $h = 0.125$ day, is $1.1 \times 10^{-11}$ at $t = 6$ years.

Table S1: Relative error of $\Phi$ computed by Algorithm 2 with respect to the Laplace-inversion reference.

| $h$ (day) | $t = 3$ years | $t = 6$ years |
| --- | --- | --- |
| 1 | $4.36 \times 10^{-10}$ | $6.93 \times 10^{-10}$ |
| 1/2 | $1.09 \times 10^{-10}$ | $1.73 \times 10^{-10}$ |
| 1/4 | $2.72 \times 10^{-11}$ | $4.33 \times 10^{-11}$ |
| 1/8 | $6.81 \times 10^{-12}$ | $1.08 \times 10^{-11}$ |
| 1/16 | $1.70 \times 10^{-12}$ | $2.71 \times 10^{-12}$ |
| 1/32 | $4.28 \times 10^{-13}$ | $6.81 \times 10^{-13}$ |

### 4 Supplementary Note S4: Discretization of size and age domains

This note explains how the choice of size or age discretization affects the numerical solution, even though the continuous formulations are equivalent. The monotone change of variables

$$\tau(x) = \int_{x_0}^{x} \frac{du}{g(u)}, \qquad \rho(x;t) = \frac{\phi(\tau(x);t)}{g(x)},$$

maps a uniform grid in one variable into a non-uniform grid in the other. Consequently, the effective numerical resolution depends on whether the problem is discretized first in $x$ or in $\tau$.

#### 4.1 Size-first vs. age-first

At the continuous level, the size- and age-structured formulations are equivalent under the bijection $x \leftrightarrow \tau(x)$. At finite resolution, however, this leads to two distinct numerical roadmaps:

- *size-first:* choose a grid $x_i$ on $[x_0, x_p(T)]$, solve for $\rho(x_i;t)$, and reconstruct

$$\tau_i = \tau(x_i), \qquad \phi(\tau_i;t) = g(x_i)\rho(x_i;t).$$

- *age-first:* choose a grid $\tau_j$ on $[0,T]$, solve for $\phi(\tau_j;t)$, and reconstruct

$$x_j = x(\tau_j), \qquad \rho(x_j;t) = \frac{\phi(\tau_j;t)}{g(x_j)}.$$

Thus, at finite resolution, the two approaches differ mainly through the mesh distortion induced by the nonlinear map $x \leftrightarrow \tau$.

For Gompertz growth, $g(x) = ax \ln\left(\frac{b}{x}\right)$, equal intervals in size do not correspond to equal intervals in age. Since $\frac{d\tau}{dx} = \frac{1}{g(x)}$, a uniform $x$-grid may give poor resolution in age, particularly because the metastatic sizes considered can span many orders of magnitude. Conversely, for a uniform $\tau$-grid,

$$\Delta x_j \simeq g(x_j)\Delta\tau.$$

Thus, the spacing in size is larger where growth is faster and becomes smaller as $x$ approaches the carrying capacity $b$, where $g(x) \to 0$. Therefore, the resolution of a numerical grid depends on whether size, relative size, or age is considered; see Figure S1(C,D).

#### 4.2 Impact on numerical accuracy

The two discretizations are not equivalent at finite resolution. In the renewal equation, the boundary flux is particularly sensitive to the small-$s$ part of the convolution integral, where $\Phi(t-s)$ samples values close to the current time $t$. A uniform $x$-grid maps this part of the integral to a very coarse age/time variable; for the parameter set of Section 5 at $T = 5$ years with

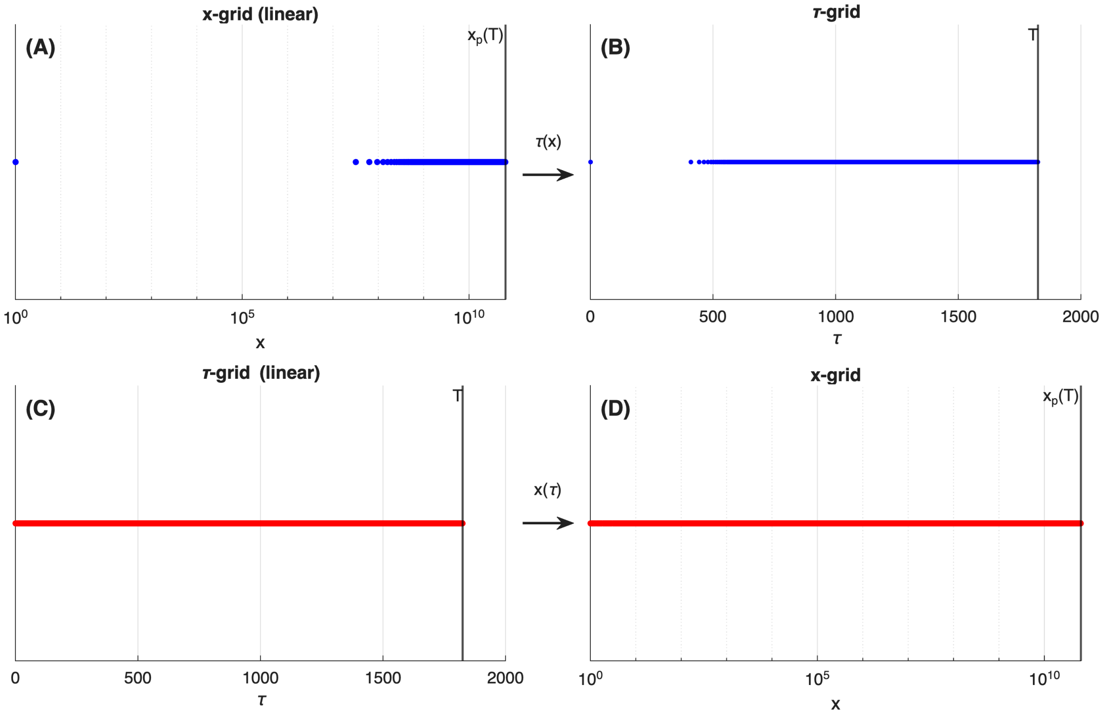


Figure S1: **Grid distributions at $T = 5$ years.** **(A)** Linear $x$-grid shown on a logarithmic $x$-axis. **(B)** Corresponding mapped $\tau(x)$-grid. **(C)** Uniform $\tau$-grid. **(D)** Corresponding mapped $x(\tau)$-grid.

1000 $x$-grid points, the second size-grid point corresponds to $\tau \approx 443$ days. Thus the interval $(0, 443]$ days is represented by a single quadrature panel, producing a large error in the renewal flux. This error propagates through

$$\phi(\tau; t) = \Phi(t - \tau), \qquad \rho(x; t) = \frac{\phi(\tau(x); t)}{g(x)}.$$

Figure S2 illustrates this effect. On the $\tau$-grid induced by a uniform $x$-grid, the age density $\phi(\tau; T)$ lies one to two orders of magnitude above the uniform-$\tau$-grid solution over the resolved interval, and more near $T$ (left); on a uniform $x$-grid the size density shows the same bias (right). These results motivate the age-first strategy used in the main text: solve on a uniform $\tau$-grid and reconstruct size-dependent quantities only at output time.

### 5 Supplementary Note S5: Age moments, Volterra representation, and visible metastases

In this note we first derive asymptotics for the age moments of the metastatic population, and then describe how these moments are linked through simple differential relations and a Volterra renewal equation for the total metastatic count $M_0(t)$. We also show how higher–order moments can be written explicitly in terms of $M_0(t)$, and how the same quantities are modified when only lesions above a given visibility size are counted.

#### 5.1 Asymptotics of age moments

Recall that the $k$th-order age moment at time $t$ is $M_k(t) = \int_0^t \tau^k \, \phi(\tau; t) \, d\tau$, $k = 0, 1, \ldots$, so that in particular, $M_0(t)$ is the total number of metastatic lesions at time $t$ and $M_1(t)$ is the total

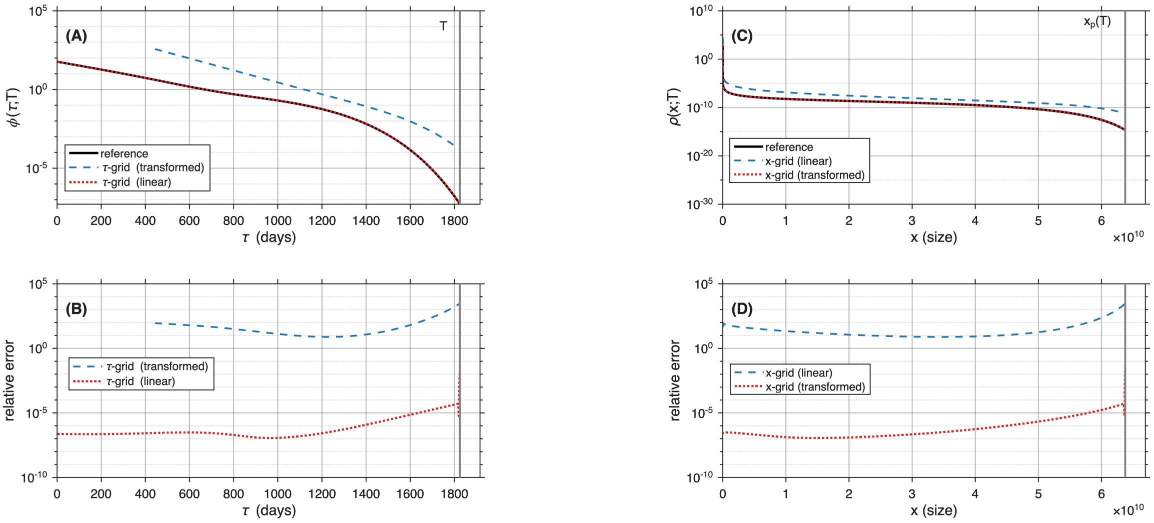


Figure S2: **Effect of grid choice on the age and size densities at $T = 5$ years.** **(A,B)** Age density $\phi(\tau; T)$ and relative error. The blue dashed curve uses the transformed $\tau$-grid induced by a linear $x$-grid, while the red dotted curve uses the uniform $\tau$-grid; $T$ marks the final time. **(C,D)** Final size distribution $\rho(x; T)$ and relative error. The blue dashed curve uses the linear $x$-grid, while the red dotted curve uses the transformed $x$-grid induced by a uniform age grid; $x_p(T)$ marks the primary-tumor size. Errors are computed relative to the renewal reference.

accumulated age of all lesions at time $t$. Using the relation $\phi(\tau; t) = \Phi(t - \tau)$, the moments are given as

$$M_k(t) = \int_0^t \tau^k \, \Phi(t - \tau) \, d\tau = \int_0^t (t - u)^k \, \Phi(u) \, du, \qquad k = 0, 1, \ldots. \tag{S38}$$

**Proposition 1.** Assume that the boundary flux $\Phi$ is locally bounded and satisfies $\Phi(t) \sim A e^{\lambda_0 t}$ as $t \to \infty$, with $A > 0$ and $\lambda_0 > 0$. Then, for each fixed $k = 0, 1, 2, \ldots$,

$$M_k(t) \sim A e^{\lambda_0 t} \frac{\gamma(k + 1, \lambda_0 t)}{\lambda_0^{k+1}} \sim A \frac{k!}{\lambda_0^{k+1}} e^{\lambda_0 t}, \qquad (t \to \infty), \tag{S39}$$

where $\gamma(\alpha, z) = \int_0^z u^{\alpha - 1} e^{-u} \, du$ denotes the lower incomplete gamma function.

*Proof.* Starting from (S38), we replace $\Phi(u)$ by its asymptotic form $A e^{\lambda_0 u}$. This replacement is justified by splitting the integral at a fixed, sufficiently large time $U$: the contribution from $0 \leq u \leq U$ grows at most as $t^k$ and is negligible compared with $e^{\lambda_0 t}$, while, after a sufficiently large time $U$, $\Phi(u)$ remains as close as desired to $A e^{\lambda_0 u}$ in relative terms. Thus,

$$\begin{aligned} M_k(t) &= \int_0^t (t - u)^k \Phi(u) \, du \sim A \int_0^t (t - u)^k e^{\lambda_0 u} \, du \\ &= A e^{\lambda_0 t} \int_0^t s^k e^{-\lambda_0 s} \, ds = A e^{\lambda_0 t} \frac{\gamma(k + 1, \lambda_0 t)}{\lambda_0^{k+1}}, \end{aligned} \tag{S40}$$

where the change of variables $s = t - u$ has been used.

The lower incomplete gamma function satisfies the identity $\gamma(a, x) + \Gamma(a, x) = \Gamma(a)$, where $\Gamma(a, x)$ is the upper incomplete gamma function. For fixed $a > 0$, the large-$x$ behavior of $\Gamma(a, x)$ yields $\Gamma(a, x) \to 0$ as $x \to \infty$ (see, e.g., Abramowitz and Stegun, 1964, Eq. (6.5.32)), and therefore $\gamma(a, x) \to \Gamma(a)$. Setting $a = k + 1$ and $x = \lambda_0 t$ gives $\gamma(k + 1, \lambda_0 t) \to \Gamma(k + 1) = k!$ as $t \to \infty$. Substituting into (S40) leads to (S39). $\square$

Thus all age moments grow with the same exponential rate $\lambda_0$, differing only in their coefficients.

#### 5.2 Moment equations

**Proposition 2.** For a boundary flux $\Phi$ continuous for $t > 0$, the age moments satisfy, for all $t > 0$,

$$M_0'(t) = \Phi(t), \qquad M_k'(t) = k\, M_{k-1}(t), \quad k = 1, 2, \ldots, \tag{S41}$$

where $M_k'(t) = \frac{d}{dt} M_k(t)$ and $\Phi(t) = \phi(0; t)$ is the boundary birth flux.

*Proof.* The hierarchy (S41) is the standard moment chain associated with age-structured transport equations (Cushing, 1998). Here, we derive it directly from the characteristic representation using Leibniz' rule. With $\phi(\tau; t) = \Phi(t - \tau)$ for $0 \leq \tau < t$ and the change of variables $u = t - \tau$, we obtain

$$M_k(t) = \int_0^t \tau^k \phi(\tau; t)\, d\tau = \int_0^t (t - u)^k \Phi(u)\, du. \tag{S42}$$

For $k = 0$, differentiation gives

$$M_0'(t) = \frac{d}{dt} \int_0^t \Phi(u)\, du = \Phi(t). \tag{S43}$$

For $k \geq 1$, Leibniz' rule gives

$$\begin{aligned} M_k'(t) &= \frac{d}{dt} \int_0^t (t - u)^k \Phi(u)\, du \\ &= k \int_0^t (t - u)^{k-1} \Phi(u)\, du \\ &= k\, M_{k-1}(t), \end{aligned} \tag{S44}$$

since the upper-endpoint term vanishes. $\square$

#### 5.3 Volterra equation for $M_0(t)$

Recall that the boundary flux $\Phi(t)$ satisfies the renewal (Volterra) equation:

$$\Phi(t) = \beta(x_p(t)) + \int_0^t \beta(x(s))\, \Phi(t - s)\, ds, \qquad t > 0. \tag{S45}$$

We now derive the corresponding Volterra equation for the total number of metastatic lesions $M_0(t)$.

**Proposition 3.** If $\phi(\tau; 0) = 0$ for all $\tau \geq 0$, then $M_0(t)$ satisfies

$$M_0(t) = \int_0^t \beta(x_p(u))\, du + \int_0^t \beta(x(s))\, M_0(t - s)\, ds, \qquad t > 0. \tag{S46}$$

*Proof.* From Proposition 2 we have $M_0'(t) = \Phi(t)$ for all $t > 0$. Substituting this identity into the renewal equation for $\Phi$ yields

$$M_0'(t) = \beta(x_p(t)) + \int_0^t \beta(x(s))\, M_0'(t - s)\, ds. \tag{S47}$$

Integrating (S47) in time from 0 to $t$ and using $M_0(0) = 0$ yields (S46). $\square$

#### 5.4 Higher-order moments in terms of $M_0(t)$

The entire moment hierarchy can be expressed in closed form in terms of the zeroth moment.

**Proposition 4.** For all $t > 0$ and all integers $k \geq 1$,

$$M_k(t) = k \int_0^t (t-u)^{k-1} \, M_0(u) \, du. \tag{S48}$$

*Proof.* For $0 \leq \tau \leq t$, the characteristic representation gives $\phi(\tau; t) = \Phi(t-\tau) = M_0'(t-\tau)$, so

$$\begin{aligned} M_k(t) &= \int_0^t \tau^k \, \phi(\tau; t) \, d\tau = \int_0^t \tau^k \, M_0'(t-\tau) \, d\tau \\ &= \int_0^t (t-u)^k \, M_0'(u) \, du, \end{aligned} \tag{S49}$$

after the change of variable $u = t - \tau$. Integrating by parts and using $M_0(0) = 0$ yields (S48). $\square$

#### 5.5 Lower truncated zeroth-order moment (visible metastases)

We consider metastases visible when their size is at least a prescribed detection threshold $x_{\text{vis}}$. Let $\tau_{\text{vis}}$ be the corresponding age threshold, determined by the growth law $x(\tau)$ via

$$x_{\text{vis}} = x(\tau_{\text{vis}}).$$

Lesions younger than $\tau_{\text{vis}}$ remain below the detection threshold; only those with age $\tau \geq \tau_{\text{vis}}$ contribute to the visible metastatic count $M_0^{(\tau_{\text{vis}})}(t)$. Thus the number of visible metastases is simply a time-shifted version of the total metastatic count, with a delay equal to the time needed for a newly seeded colony to grow from the initial size $x_0$ to the detection threshold.

**Definition 1.** For $t \geq \tau_{\text{vis}}$, the lower truncated zeroth-order moment

$$M_0^{(\tau_{\text{vis}})}(t) = \int_{\tau_{\text{vis}}}^t \phi(\tau; t) \, d\tau, \qquad t \geq \tau_{\text{vis}}, \tag{S50}$$

represents the number of visible (macroscopic) metastases at time $t$. For $t < \tau_{\text{vis}}$ we set $M_0^{(\tau_{\text{vis}})}(t) = 0$.

**Proposition 5.** Assume $\phi(\tau; 0) = 0$ for all $\tau \geq 0$. Then, for all $t \geq \tau_{\text{vis}}$,

(i) the number of visible metastases is a time-shifted version of the total metastatic count,

$$M_0^{(\tau_{\text{vis}})}(t) = M_0(t - \tau_{\text{vis}}); \tag{S51}$$

(ii) its rate of increase, for $t > \tau_{\text{vis}}$, is given by

$$\frac{d}{dt} \, M_0^{(\tau_{\text{vis}})}(t) = \Phi(t - \tau_{\text{vis}}) \, H(t - \tau_{\text{vis}}); \tag{S52}$$

(iii) and it satisfies the renewal (Volterra) equation

$$M_0^{(\tau_{\text{vis}})}(t) = \int_0^{t-\tau_{\text{vis}}} \beta(x_p(u)) \, du + \int_0^t \beta(x(s)) \, M_0^{(\tau_{\text{vis}})}(t-s) \, ds. \tag{S53}$$

*Proof.* Using the characteristic representation $\phi(\tau; t) = \Phi(t-\tau) \, H(t-\tau)$ and the fact that $\Phi(u) = 0$ for $u < 0$, we obtain, for $t \geq \tau_{\text{vis}}$,

$$\begin{aligned} M_0^{(\tau_{\text{vis}})}(t) &= \int_{\tau_{\text{vis}}}^t \phi(\tau; t) \, d\tau = \int_{\tau_{\text{vis}}}^t \Phi(t-\tau) \, d\tau \\ &= \int_0^{t-\tau_{\text{vis}}} \Phi(u) \, du = M_0(t - \tau_{\text{vis}}), \end{aligned} \tag{S54}$$

which proves (i). Differentiating (S51) with respect to $t$ gives

$$\frac{d}{dt} M_0^{(\tau_{\text{vis}})}(t) = M_0'(t - \tau_{\text{vis}}) = \Phi(t - \tau_{\text{vis}})\, H(t - \tau_{\text{vis}}),$$

where we used $M_0' = \Phi$ from Proposition 2, which yields (ii).

Finally, since $M_0(t)$ satisfies the Volterra equation (S46), we evaluate it at $t - \tau_{\text{vis}}$ and use (i):

$$M_0(t - \tau_{\text{vis}}) = \int_0^{t - \tau_{\text{vis}}} \beta(x_p(u))\, du + \int_0^{t - \tau_{\text{vis}}} \beta(x(s))\, M_0(t - \tau_{\text{vis}} - s)\, ds.$$

Writing $M_0(t - \tau_{\text{vis}}) = M_0^{(\tau_{\text{vis}})}(t)$ and $M_0(t - \tau_{\text{vis}} - s) = M_0^{(\tau_{\text{vis}})}(t - s)$, and extending the upper limit of the second integral to $t$ (the integrand vanishes for $s > t - \tau_{\text{vis}}$), we obtain (S53). This proves (iii). $\square$

#### 5.6 Asymptotics of truncated moments for visible metastases

For a fixed visibility age $\tau_{\text{vis}} > 0$ and any integer $k \geq 0$, we define the truncated age moments

$$M_k^{(\tau_{\text{vis}})}(t) = \int_{\tau_{\text{vis}}}^{t} \tau^k\, \phi(\tau; t)\, d\tau, \qquad t \geq \tau_{\text{vis}}, \tag{S55}$$

so that $M_0^{(\tau_{\text{vis}})}(t)$ coincides with the visible count in (S50).

**Proposition 6.** Assume that the boundary flux satisfies $\Phi(t) \sim A e^{\lambda_0 t}$ as $t \to \infty$ with $\lambda_0 > 0$. Then, for each fixed $k \geq 0$ and fixed $\tau_{\text{vis}} > 0$,

$$M_k^{(\tau_{\text{vis}})}(t) \sim A\, \frac{\Gamma(k+1, \lambda_0 \tau_{\text{vis}})}{\lambda_0^{k+1}}\, e^{\lambda_0 t}, \qquad (t \to \infty), \tag{S56}$$

where $\Gamma(a, z) = \int_z^\infty u^{a-1} e^{-u}\, du$ is the upper incomplete gamma function.

*Proof.* Using the relation $\phi(\tau; t) = \Phi(t - \tau)$ for $0 \leq \tau \leq t$, the truncated moments (S55) can be written as

$$M_k^{(\tau_{\text{vis}})}(t) = \int_{\tau_{\text{vis}}}^{t} \tau^k\, \Phi(t - \tau)\, d\tau. \tag{S57}$$

The same splitting argument used in Proposition 1, applied with $u = t - \tau$, justifies replacing $\Phi(t - \tau)$ by $A e^{\lambda_0 (t - \tau)}$ under the integral. Thus,

$$M_k^{(\tau_{\text{vis}})}(t) \sim A \int_{\tau_{\text{vis}}}^{t} \tau^k\, e^{\lambda_0 (t - \tau)}\, d\tau = A e^{\lambda_0 t} \int_{\tau_{\text{vis}}}^{t} \tau^k e^{-\lambda_0 \tau}\, d\tau.$$

Since $\tau^k e^{-\lambda_0 \tau}$ is integrable on $[\tau_{\text{vis}}, \infty)$ for $\lambda_0 > 0$, the upper limit $t$ can be extended to $+\infty$ as $t \to \infty$, and

$$M_k^{(\tau_{\text{vis}})}(t) \sim A e^{\lambda_0 t} \int_{\tau_{\text{vis}}}^{\infty} \tau^k e^{-\lambda_0 \tau}\, d\tau.$$

With the change of variables $u = \lambda_0 \tau$ (so $\tau = u/\lambda_0$, $d\tau = du/\lambda_0$), we find

$$\int_{\tau_{\text{vis}}}^{\infty} \tau^k e^{-\lambda_0 \tau}\, d\tau = \frac{1}{\lambda_0^{k+1}} \int_{\lambda_0 \tau_{\text{vis}}}^{\infty} u^k e^{-u}\, du = \frac{\Gamma(k+1, \lambda_0 \tau_{\text{vis}})}{\lambda_0^{k+1}},$$

which gives (S56). $\square$

##### 5.7 Exact relation between visible and full mean ages

The mean age of visible metastases is related to the mean age of all metastases at an earlier time.

**Proposition 7.** For any fixed $\tau_{\text{vis}} > 0$ and $t > \tau_{\text{vis}}$ such that $M_0(t - \tau_{\text{vis}}) > 0$,

$$\frac{M_1^{(\tau_{\text{vis}})}(t)}{M_0^{(\tau_{\text{vis}})}(t)} - \tau_{\text{vis}} = \frac{M_1(t - \tau_{\text{vis}})}{M_0(t - \tau_{\text{vis}})}. \tag{S58}$$

*Proof.* Using $\phi(\tau; t) = \Phi(t - \tau)$ and substituting $s = \tau - \tau_{\text{vis}}$ in the definitions of the visible moments, we obtain

$$\begin{aligned} M_0^{(\tau_{\text{vis}})}(t) &= \int_0^{t - \tau_{\text{vis}}} \Phi(t - \tau_{\text{vis}} - s)\, ds \\ &= M_0(t - \tau_{\text{vis}}), \end{aligned} \tag{S59}$$

and

$$\begin{aligned} M_1^{(\tau_{\text{vis}})}(t) &= \int_0^{t - \tau_{\text{vis}}} (s + \tau_{\text{vis}}) \Phi(t - \tau_{\text{vis}} - s)\, ds \\ &= M_1(t - \tau_{\text{vis}}) + \tau_{\text{vis}} M_0(t - \tau_{\text{vis}}). \end{aligned} \tag{S60}$$

Dividing by $M_0^{(\tau_{\text{vis}})}(t) = M_0(t - \tau_{\text{vis}})$ and subtracting $\tau_{\text{vis}}$ gives (S58). □

#### 6 Supplementary Note S6: Moments of the size distribution via the zeroth-order age moment $M_0(t)$

For $k \geq 0$, we define the moments of the size-distribution $\rho(x; t)$ as

$$M_k^{(\rho)}(t) = \int_{x_0}^{x_{\max}} x^k\, \rho(x; t)\, dx, \tag{S61}$$

which summarize how the metastatic population is distributed in size: for example, $M_0^{(\rho)}(t)$ is the total number of lesions and $M_1^{(\rho)}(t)$ is the total metastatic size.

*Remark.* When no metastases are present at $t = 0$, their sizes at time $t$ lie in the interval $x_0 \leq x \leq x(t)$, where $x(t)$ is the size reached by a lesion that starts from $x_0$ and grows for time $t$. Equivalently, integration may be performed over $[x_0, b)$ by setting $\rho(x, t) = 0$ for $x > x(t)$. If the primary tumor follows the same growth law and also starts from $x_0$ at $t = 0$, then $x(t) = x_p(t)$.

**Proposition 8 (Size moments in terms of $M_0$).** For all $k \geq 0$,

$$M_k^{(\rho)}(t) = [x(\tau = 0)]^k\, M_0(t) \;+\; k \int_0^t [x(u)]^{k-1} g(x(u))\, M_0(t - u)\, du. \tag{S62}$$

*Proof.* Using the change of variables $x \leftrightarrow \tau$ and the relation $\rho(x; t)\, dx = \phi(\tau; t)\, d\tau$, together with $\phi(\tau; t) = M_0'(t - \tau)$ for $0 \leq \tau \leq t$, we obtain

$$\begin{aligned} M_k^{(\rho)}(t) &= \int_{x_0}^{x_{\max}} x^k\, \rho(x; t)\, dx \\ &= \int_0^t [x(\tau)]^k\, \phi(\tau; t)\, d\tau \\ &= \int_0^t [x(\tau)]^k\, M_0'(t - \tau)\, d\tau. \end{aligned} \tag{S63}$$

Integrating by parts in (S63) and using $M_0(0) = 0$ yields (S62). □

*Special cases.* For $k = 0$,

$$M_0^{(\rho)}(t) = M_0(t) \equiv \int_0^t \beta\big(x_p(u)\big)\, du + \int_0^t \beta\big(x(s)\big)\, M_0(t - s)\, ds, \tag{S64}$$

which coincides with the renewal equation (S46) for the total number of metastases. For $k = 1$, we obtain

$$M_1^{(\rho)}(t) = x(0)\, M_0(t) + \int_0^t g\big(x(u)\big)\, M_0(t-u)\, du. \tag{S65}$$

*Remarks (Connection with Hartung's relations (Hartung, 2015)).* Under the assumptions $\phi(\tau; 0) = 0$ and $x'(\tau) = g(x(\tau))$, the expression (S64) for the total number of metastases $M_0^{(\rho)}(t)$ agrees with Hartung's renewal equation in Hartung (2015).

For the total metastatic size, $M_1^{(\rho)}(t)$, the representation (S65) is equivalent to Hartung's renewal equation derived directly from the size-structured model:

$$M_1^{(\rho)}(t) = \int_0^t \beta\big(x_p(u)\big)\, x(t-u)\, du \;+\; \int_0^t \beta\big(x(s)\big)\, M_1^{(\rho)}(t-s)\, ds. \tag{S66}$$

Equivalence follows by inserting (S46) into (S65) and then integrating by parts, with a subsequent change in the order of integration in the time variables. From a computational point of view, (S65) yields $M_1^{(\rho)}(t)$ from a single time integral once $M_0(t)$ is known, whereas (S66) requires solving a separate renewal equation for $M_1^{(\rho)}(t)$.

### 7 Supplementary Note S7: Complex roots and rate of approach

This note derives how the flux $\Phi(t)$ approaches its asymptotic law $Ae^{\lambda_0 t}$. The approach is governed by the complex roots of $\tilde{L}(s) = 1$: we first evaluate $\tilde{L}$ for complex $s$, then compute the roots and the oscillations they add to $\Phi$, give their values for the parameters of Section 5 of the main text, and derive the times after which these oscillations can be neglected.

#### 7.1 Evaluation of $\tilde{L}$ for complex $s$

The Laplace integral of $L$ converges only for $\operatorname{Re} s > 0$, where (S23), the identity (S25) and Kummer's transformation (used in (S27)) give

$$\tilde{L}(s) = \frac{m}{s}\, F\Big(1, \frac{s}{a} + 1, c \ln b\Big). \tag{S67}$$

The right-hand side is defined for all complex $s$ except $s = -na$, $n = 0, 1, 2, \ldots$, and provides the analytic continuation of $\tilde{L}$, which has simple poles at these points. With $L_p = L$, the transform of the flux is $\tilde{\Phi} = \tilde{L}/(1 - \tilde{L})$, which is regular at these poles (it tends to $-1$). Its only singularities are therefore the roots of $\tilde{L}(s) = 1$.

We evaluate (S67) from the series (S18): with $\beta = s/a + 1$ and $z = c \ln b$,

$$\tilde{L}(s) = \frac{m}{s} \sum_{n=0}^{\infty} \frac{z^n}{(\beta)_n}, \qquad \tilde{L}'(s) = -\frac{\tilde{L}(s)}{s} - \frac{m}{a\,s} \sum_{n=1}^{\infty} \frac{z^n}{(\beta)_n} \sum_{j=0}^{n-1} \frac{1}{\beta + j}, \tag{S68}$$

where $(\beta)_n = \beta(\beta + 1) \cdots (\beta + n - 1)$.

#### 7.2 Roots and deviation from the asymptotic law

We solve $\tilde{L}(s) = 1$ by Newton's method, on the real axis for $\lambda_0$ and from a grid of complex starting points for the complex roots. These occur in conjugate pairs $s_k = \sigma_k \pm i\omega_k$, $\omega_k > 0$, which we order by decreasing real part, $k = 1, 2, \ldots$. Since $L > 0$, $|\tilde{L}(s)| < \tilde{L}(\operatorname{Re} s)$ for $\operatorname{Re} s > 0$ and $\operatorname{Im} s \neq 0$, so every complex root has $\sigma_k < \lambda_0$. On inverting $\tilde{\Phi}(s)$, each pair adds to $\Phi$ an oscillation that decays relative to the asymptotic law, at the rate $r_k = \lambda_0 - \sigma_k > 0$. Keeping the first $K$ pairs gives

$$\frac{\Phi(t)}{Ae^{\lambda_0 t}} - 1 \approx \sum_{k=1}^{K} a_k\, e^{-r_k t} \cos(\omega_k t + \theta_k), \qquad a_k\, e^{i\theta_k} = \frac{2\, \tilde{L}'(\lambda_0)}{\tilde{L}'(\sigma_k + i\omega_k)}. \tag{S69}$$

The $k$th term is an oscillation of period $2\pi/\omega_k$ and amplitude $a_k e^{-r_k t}$. Since $r_1 < r_2 < \ldots$, each oscillation decays faster than the one before.

##### 7.3 Values

For the parameters of Section 5 of the main text, Table S2 lists the real root $\lambda_0$ ($k = 0$) and the two complex pairs with the largest real parts found ($k = 1, 2$). Row $k = 1$ gives the constants of Eq. (58) of the main text; the agreement of that equation with the numerical solution (main text, Figure 1) indicates that no root with a larger real part was missed.

Table S2: Roots of $\tilde{L}(s) = 1$ with the largest real parts: the real root $\lambda_0$ ($k = 0$), which gives the asymptotic law $Ae^{\lambda_0 t}$, and the complex pairs $s_k = \sigma_k \pm i\omega_k$ ($k = 1, 2$), with the period $2\pi/\omega_k$, decay rate $r_k = \lambda_0 - \sigma_k$, amplitude $a_k$ and phase $\theta_k$ of their oscillations in (S69).

| $k$ | $\sigma_k$ ($\text{day}^{-1}$) | $\omega_k$ ($\text{day}^{-1}$) | $2\pi/\omega_k$ (days) | $r_k$ ($\text{day}^{-1}$) | $a_k$ | $\theta_k$ (rad) |
| --- | --- | --- | --- | --- | --- | --- |
| 0 | $\lambda_0 = 5.9032 \times 10^{-3}$ | 0 | – | – | – | – |
| 1 | $3.4329 \times 10^{-3}$ | $7.2389 \times 10^{-3}$ | 868.0 | $2.4703 \times 10^{-3}$ | 2.078 | 0.611 |
| 2 | $-2.3032 \times 10^{-3}$ | $1.2743 \times 10^{-2}$ | 493.1 | $8.2064 \times 10^{-3}$ | 2.084 | 0.967 |

##### 7.4 Regime times

The sum (S69) can be shortened in two ways, and each is accurate only after a certain time. Let $\varepsilon$ be the accuracy required.

*Keeping one oscillation.* If only the first term of (S69) is kept, the largest term left out is the second oscillation. We require it to be at most $\varepsilon$ times as large as the first:

$$a_2 \, e^{-r_2 t} \leq \varepsilon \, a_1 \, e^{-r_1 t} \quad \Longleftrightarrow \quad t \geq t_1 = \frac{1}{r_2 - r_1} \ln \frac{a_2}{a_1 \varepsilon}. \tag{S70}$$

*Keeping no oscillation.* If the asymptotic law is used alone, the largest term left out is the first oscillation. We require its amplitude to be at most $\varepsilon$:

$$a_1 \, e^{-r_1 t} \leq \varepsilon \quad \Longleftrightarrow \quad t \geq t_2 = \frac{1}{r_1} \ln \frac{a_1}{\varepsilon}. \tag{S71}$$

With the values of Table S2, $\varepsilon = 0.01$ gives $t_1 = 803$ days (2.2 years) and $t_2 = 2160$ days (5.9 years), and $\varepsilon = 0.1$ gives $t_1 = 402$ days (1.1 years) and $t_2 = 1228$ days (3.4 years). Since $t_1 < t_2$, the two times define the three regimes of Section 5.2 of the main text: for $t < t_1$ more than one oscillation term is needed (*transient regime*); for $t_1 < t < t_2$ one oscillation term is needed and is enough (*oscillatory regime*); for $t > t_2$ none is needed (*asymptotic regime*).

### 8 Supplementary Note S8: Notation

| **Symbol** | **Meaning** |
| --- | --- |
| $t$ | time (days) |
| $T$ | final observation time (days) |
| $\tau$ | lesion age, i.e. time since birth at $x = x_0$ (days) |
| $h$ | time and age step, $h = \Delta t = \Delta\tau$ (days) |
| $N$ | number of time steps, $h = T/N$ |
| $x$ | number of cells in a metastatic lesion |
| $x_p(t)$ | size of the primary tumor at time $t$ (cells) |
| $x_0$ | size at birth ($x_0 = 1$ cell) |
| $x_{\max}$ | upper bound of the size domain ($x_{\max} = b$ for Gompertz growth) |
| $x(\tau)$ | age–size map: size of a lesion of age $\tau$ |
| $\tau(x)$ | inverse map: age of a lesion of size $x$ |
| $x_{\mathrm{vis}}$ | detection (visibility) threshold in tumor size (cells) |
| $\tau_{\mathrm{vis}}$ | visibility age, defined implicitly by $x_{\mathrm{vis}} = x(\tau_{\mathrm{vis}})$ (days) |
| $g(x)$ | growth rate of a lesion of size $x$ |
| $a$ | Gompertz growth rate |
| $b$ | Gompertz carrying capacity |
| $\beta(x)$ | emission (seeding) rate of metastases from a lesion of size $x$ |
| $m$ | coefficient in the power-law emission $\beta(x) = mx^c$ |
| $c$ | exponent in the power-law emission $\beta(x) = mx^c$ |

| **Symbol** | **Meaning** |
| --- | --- |
| $\rho(x;t)$ | size distribution of metastases at size $x$ and time $t$ |
| $\phi(\tau;t)$ | age distribution of metastases of age $\tau$ at time $t$ |
| $\Phi(t)$ | boundary birth flux, $\Phi(t) = \phi(0;t)$ |
| $L(t)$ | metastatic emission kernel, $L(t) = \beta(x(t))$ |
| $L_p(t)$ | primary emission kernel, $L_p(t) = \beta(x_p(t))$ |
| $\tilde{L}(s)$, $\tilde{L}_p(s)$, $\tilde{\Phi}(s)$ | Laplace transforms of $L(t)$, $L_p(t)$ and $\Phi(t)$ |
| $M_k(t)$ | $k$th moment of the age distribution $\phi(\cdot;t)$ |
| $M_0(t)$ | total number of metastases at time $t$ |
| $M_1(t)$ | first age moment at time $t$ |
| $M_k^{(\rho)}(t)$ | $k$th moment of the size distribution $\rho(\cdot;t)$ |
| $M_k^{(\tau_{\text{vis}})}(t)$ | truncated $k$th age moment for $\tau \geq \tau_{\text{vis}}$ |
| $M_0^{(\tau_{\text{vis}})}(t)$ | number of visible metastases ($\tau \geq \tau_{\text{vis}}$) at time $t$ |
| $R_0$ | expected number of new lesions produced by one lesion during its lifetime |
| $K(\tau)$ | reproduction kernel, $K(\tau) = \beta(x(\tau))\,l(\tau)$ |
| $l(\tau)$ | survivorship at age $\tau$ |
| $\lambda_0$ | Malthusian parameter (asymptotic exponential growth rate, $\text{day}^{-1}$) |
| $\lambda_1$ | dimensionless exponent such that $\lambda_0 = a\,\lambda_1$ |
| $A$ | asymptotic amplitude in $\Phi(t) \sim A\,e^{\lambda_0 t}$ as $t \to \infty$ ($\text{day}^{-1}$) |
| $\tilde{c}(\lambda_1)$ | series defined in Eq. (S16) |
| $F(p,q,z)$ | Kummer confluent hypergeometric function, Eq. (S18) |
| $\gamma(\alpha,z)$, $\Gamma(\alpha,z)$ | lower and upper incomplete gamma functions |
| $H(u)$ | Heaviside step function |
| $s_k = \sigma_k \pm i\omega_k$ | complex roots of $\tilde{L}(s) = 1$ |

Table S3: Summary of the main symbols and notation used in the age–structured and size–structured metastatic model.
